# Early Neurogenesis Disruption in the Human Hippocampus as a Putative Driver of Depression Risk

**DOI:** 10.64898/2026.12.16.774462

**Authors:** Linda Kvastad, Embla Steiner, Samuel Bernard, Julia Reinius, Ionut Dumitru, Marta Paterlini, Kanar Alkass, Henrik Druid, Mikael Landén, Jonas Frisén

## Abstract

Hippocampal neurogenesis occurs throughout life in the human brain, with reduced levels associated with depression. Whether a long-term reduced adult neurogenesis constitutes a risk of developing depression is not known. By integrating trait-associated gene sets with single-nucleus RNA sequencing data of the childhood hippocampus, we found that depression-associated genes are preferentially expressed in the dentate gyrus granule cell neurogenic lineage, with peak enrichment during the transition from neuroblasts to young neurons, prompting us to ask whether adult neurogenesis is reduced from childhood in individuals with depression. Retrospective ¹⁴C birth-dating of neurons in the adult hippocampus identified a 4.5-fold larger subset of individuals with depression that show long-term reduced neurogenesis compared to controls. This links lifelong reduction of adult neurogenesis to depression susceptibility. Together, these findings suggest that the risk to develop depression is linked to discrete steps in the neuronal lineage maturation as well as to lifelong reduced neurogenesis.

## Main

Hippocampal neurogenesis occurs throughout life in the human brain^1–4^ and reduced adult hippocampal neurogenesis has been implicated as a component of depression. Postmortem immunohistochemistry and transcriptomics studies provide a snapshot of the neurogenic process at the time of death and have demonstrated smaller dentate gyrus volume, fewer granular neurons as well as reduced number of proliferating cells and neural precursors in individuals with major depressive disorder compared to controls^5–11^. However, these methods cannot establish if the observed reduction in neurogenesis is due to periods of reduced neurogenesis causing depressive episodes or if it is a result of a constitutively low neurogenesis throughout life. Whether disruptions of human hippocampal neurogenesis from early life contribute to increased susceptibility to depression later in life therefore remains unknown.

In animal models, many factors have been demonstrated to regulate adult neurogenesis dynamically, including physical activity, environmental enrichment and stress^12–15^, all of which are commonly altered in depression. Other influences may act more stably across life: genetic variation affects several steps in the progression of the neurogenic lineage, as demonstrated in comparisons between different inbred mouse strains^16^, while mutations in genes associated with psychiatric disorders such as schizophrenia have been shown to alter adult neurogenesis levels^17^. Early adverse experience likewise has a long-lasting impact on the number of generated neurons in adulthood^18^.

In humans, genome-wide association studies (GWAS) have identified numerous genetic variants associated with depression^19–21^, which are used in trait-gene association resources such as Open Targets^22^. Genetic association data are of particular interest because they can help identify biological processes through which genetic variation contributes to disease risk. However, the specific cell types, developmental stages, and biological processes through which depression risk variants exert their effects in the human brain remain largely unknown. Childhood may represent a particular important developmental window, as postnatal neurogenesis occurs at much higher levels during this period^2,23^, and early-life adversities may interact with genetic vulnerabilities to increase depression risk^24–27^. In adults, a recent multiomics study indicates a shift in the neurogenic lineage consistent with stalled neurogenesis in depression and noted potential genetic links^11^. However, the distribution of genetic risk across distinct stages of the neurogenic lineage during childhood has not, to our knowledge, been systematically investigated. Here, we test whether genes implicated by genetic association are enriched within neurogenic cell populations in a snRNA-seq dataset of childhood hippocampal cells from healthy individuals^28^. Enrichment in healthy tissue can identify candidate cellular contexts in which putative genetic risk may exert biological effects^29,30^. We reasoned that if risk genes were expressed preferentially in neurogenic cells during childhood, when hippocampal neurogenesis is highest, genetic variation could shape the developing dentate gyrus and result in long-term alterations in hippocampal neuron generation that persist into adulthood.

Enrichment analysis can indicate where genetic risk is likely to act, but not whether neuron generation itself differs between individuals. We therefore asked whether individuals with a history of depression show a persistent reduction in hippocampal neuron generation across life, and whether such a difference may already be established during childhood. Addressing this question requires a measure that integrates neuron generation over time rather than capturing the neurogenic process at a single point.

Retrospective birth-dating using nuclear bomb test-derived ^14^C provides such a measure. ^14^C incorporated into genomic DNA during cell division has provided evidence for ongoing neurogenesis in the adult hippocampus and yields a cumulative measure of the neurons generated over an individual’s life^31^. Because it integrates neuron generation over decades, this approach is sensitive to persistent rather than transient influences. Using this strategy, we previously observed substantial interindividual variability in the cumulative number of new neurons generated in a mixed cohort^4^. We therefore performed retrospective birth-dating of hippocampal neurons from adult individuals with a history of depression and controls, extending previously published measurements^4,32^. The resulting cohort is the largest assembled to date, allowing us to refine earlier ^14^C-based estimates^4^ of adult hippocampal neurogenesis and test whether cumulative neuron generation differs between individuals with and without depression.

## Results

### Enrichment of depression-associated genes in the childhood hippocampus

To distinguish between the genetic and pathophysiological effects of depression in the hippocampus and determine whether genetic vulnerability is detectable in early life (Fig. 1a), we assessed the enrichment of genetically associated depression-genes in the childhood human hippocampus using a recently published snRNA-seq dataset^28^ (Fig. 1b, c). Importantly, the childhood dataset was generated using a marker-independent sampling approach, enabling assessment of genetic risk across the broader cellular landscape of the hippocampus. Utilizing a major depressive disorder (MDD) gene list from Open Targets^22^, where trait-linked genes are ranked based on the strength of their genetic evidence, we assessed enrichment of both an empirically derived set of top genes (see methods) and all genes. Enrichment of MDD-associated top genes among upregulated differentially expressed genes (DEGs) was assessed for each cell type using a one-sided Fisher’s exact test. Multiple-testing correction across cell types was performed using the Bonferroni method, controlling the family-wise error rate at 0.05. To reduce data sparseness, we generated MetaCells by aggregating data from multiple cells based on their expression similarities within each cell type. We observed strong enrichment of MDD-genes in oligodendrocyte progenitor cells (OPC; odds ratio [OR] = 7.56, p.adj = 4.04 x 10^-13^), neuroblasts (NB; OR = 7.69, p.adj = 1.36 x 10^-10^), interneurons (In; OR = 5.77, p.adj = 1.51 x 10^-10^) and young granule cells (YGN; OR = 4.68, p.adj = 3.04 x 10^-7^) (Fig. 1b, Supplementary Fig. 1a, Supplementary Table 1). Finding multiple cell types from the granule cell lineage enriched for MDD-genes, we used ordered functional enrichment analysis of the MDD-associated genes also present among the DEGs, ranked by their DEG adjusted p-values. This identified synaptic signaling in YGN and neurogenesis in NB among the top-ranked biological processes (Supplementary Fig. 1b, Supplementary Table 2).

**Figure 1.**
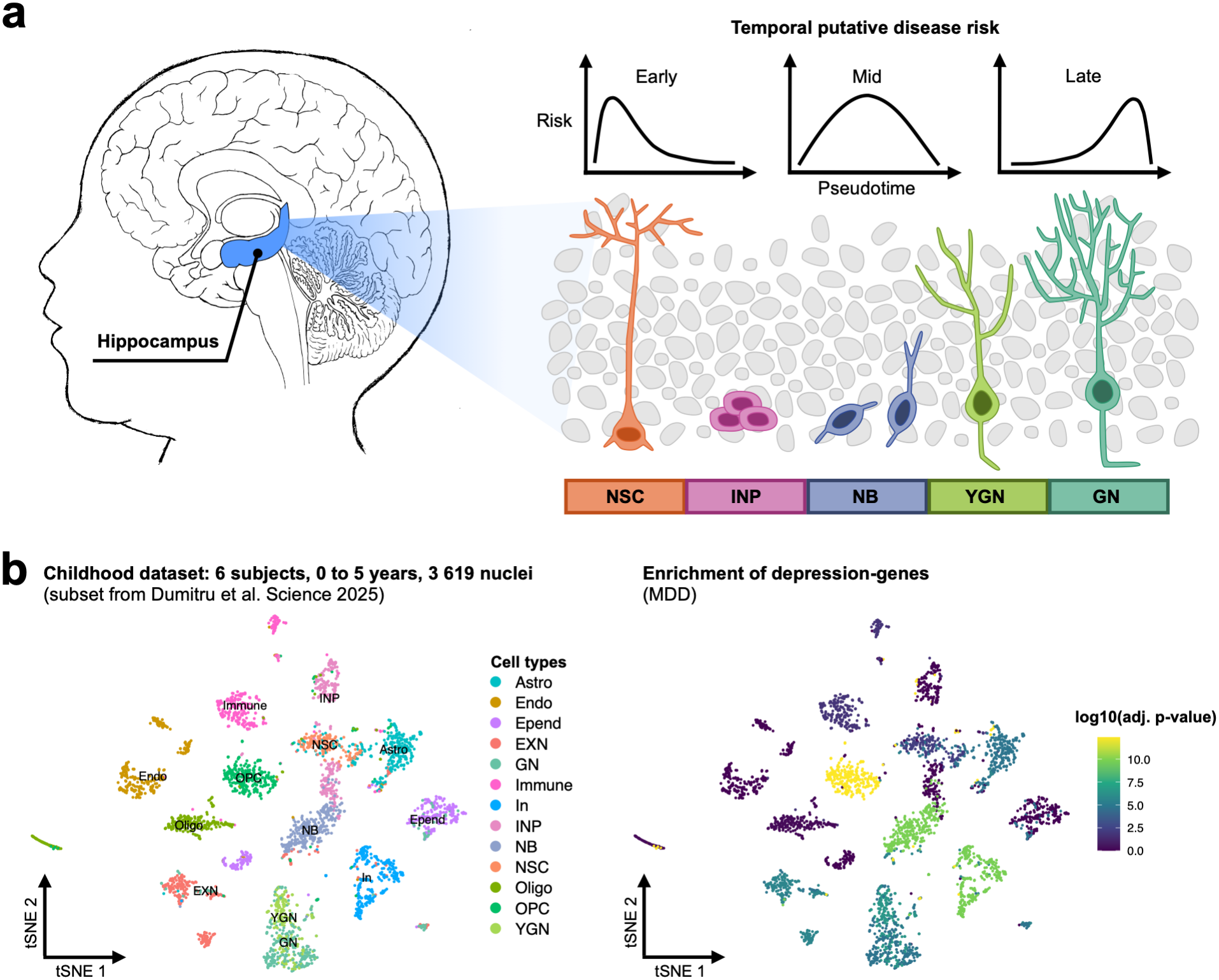
Genetically associated depression-genes are enriched in the granule cell lineage of the childhood human hippocampus. **a)** Investigating temporal disease risk patterns across the granule cell lineage in the childhood hippocampus. **b)** t-Distributed Stochastic Neighbor Embedding (t-SNE) of the snRNA-seq dataset of the childhood human hippocampus^28^ (left), and MDD enrichment among top 150 genetically associated trait genes (right). Astro = Astrocytes. Endo = Endothelial cells. Epend = Ependymal cells. EXN = Excitatory neurons. GN = Granule cells. Immune = Immune cells. In = Inhibitory neurons (GABAergic neurons). INP = Intermediate neural progenitors. NB = Neuroblasts. NSC = Neural stem cells. Oligo = Oligodendrocytes. OPC = Oligodendrocyte progenitor cells. YGN = Young granule cells (immature granule cells).

Together, these findings demonstrate that depression-associated genes are transcriptionally enriched in specific developing cell populations in the childhood human hippocampus. This convergence highlights early neurogenesis and synaptic signaling pathways as candidate biological processes through which putative genetic risk for depression may exert its effects.

### Increased putative depression-risk during the transition from neuroblasts to young granule neurons

In the hippocampus, lifelong neurogenesis is restricted to the dentate gyrus, starting from neural stem cells (NSC) that give rise to proliferating intermediate neural progenitor cells (INP). These INP cells develop into NB, which then differentiate into YGN, which in turn mature into granule neurons (GN)^28,33,34^ (Fig. 1a). To investigate patterns of putative temporal disease risk along the granule cell lineage, we developed a novel trait trajectory enrichment approach (see methods). Here, we first used a semi-supervised ordering of pseudotime windows (Fig. 2a, Supplementary Fig. 2). To identify depression-associated gene expression dynamics, we empirically selected the top 160 MDD-associated genes, where the ranked MDD gene list was divided into overlapping gene sets and evaluated for expression pattern changes along the lineage using pattern scores (see methods), which quantify the strength of linear or non-linear expression dynamics (Supplementary Fig. 3). The trait trajectory enrichment framework is publicly available in the STEAM R-package^35^.

**Figure 2.**
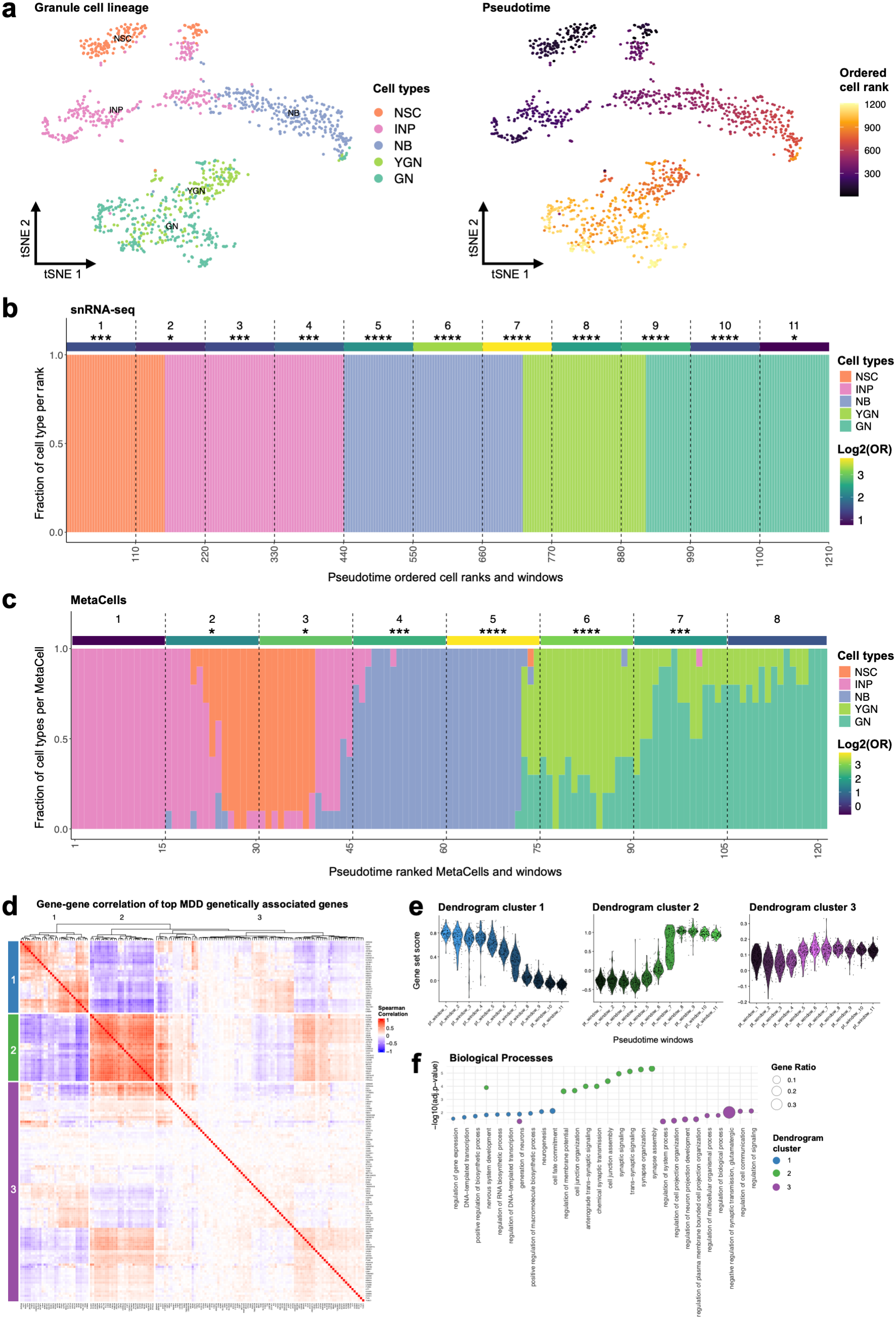
Temporal disease risk mapping along the granule cell lineage in the childhood hippocampus. **a)** t-SNE of the childhood hippocampal granule cell lineage (left), and semi-supervised pseudotime ordering along the granule linage trajectory (right). **b-c)** Trait trajectory enrichment analysis of MDD in top 160 genetically associated genes along the granule cell lineage using b) semi-supervised pseudotime ordering of snRNA-seq and c) unsupervised pseudotime ordering of MetaCells. **d)** Gene-gene correlation heatmap of top 160 MDD genetically associated genes in the semi-supervised granule cell lineage data. **e)** Gene set scores for each dendrogram cluster in d) across the semi-supervised pseudotime ordered windows. **f)** Functional enrichment analysis of each dendrogram cluster in d), showing the top 10 significant biological processes, terms are ranked by adjusted p-values (p.adj) from the unordered g:Profiler analysis. p.adj < 0.05 = *, p.adj < 0.01 = **, p.adj < 0.001 = ***, and p.adj < 0.0001 = ****.

We found the most pronounced enrichment in the pseudotime window during the NB-YGN transition (window 7; OR = 13.26, p.adj = 8.51 x 10^-19^) (Fig. 2b, Supplementary Table 3). The same observation was made when using an unsupervised pseudotime ranking with MetaCells, (window 5; OR = 14.52, p.adj = 6.47 x 10^-8^) (Fig. 2c, Supplementary Table 4). To further investigate the top 160 MDD-associated genes using semi-supervised pseudotime ordering of the granule cell lineage, we computed gene–gene correlations and identified two major clusters of co-expressed genes (Fig. 2d). We then generated gene set scores and performed functional enrichment analysis for each dendrogram cluster (Fig. 2e, f, Supplementary Table 5). Genes in cluster 1 showed early activity along the granule cell lineage and were enriched for neurogenesis-related terms, whereas genes in cluster 2 showed later activity and were enriched for synaptic signaling terms.

To further investigate how disease-risk enrichment changes along putative lineage progression within cell types, we constrained the pseudotime window boundaries to remain within individual cell types. We then again observed the most pronounced enrichment during the NB-YGN transition, with the largest effect in late NB (window 8; OR = 4.77, p.adj = 6.15 x 10^-14^) (Fig. 3a, Supplementary Table 6). In contrast to a previous study^10^, where pathophysiological effects on adult neurogenesis in depression were predominantly reported in NSCs, NBs, and the vasculature, we observed a weaker enrichment in NSC, and no endothelial enrichment for MDD in the childhood dataset (Fig. 1b, Fig. 3a, Supplementary Fig. 1a, Supplementary Tables 1 and 6). In another recent study, findings in adults with MDD suggest impaired neurogenic progression characterized by a lower number of neuroblasts, providing further evidence for disruption in the neurogenic lineage linked to depression^11^. Thus, our results focusing on the genetic contribution to depression during childhood strengthen the support for effects on the early stages of neurogenesis and indicate the NB-YGN transition as a putatively causal stage, while suggesting that vascular effect may be pathophysiological in nature.

**Figure 3.**
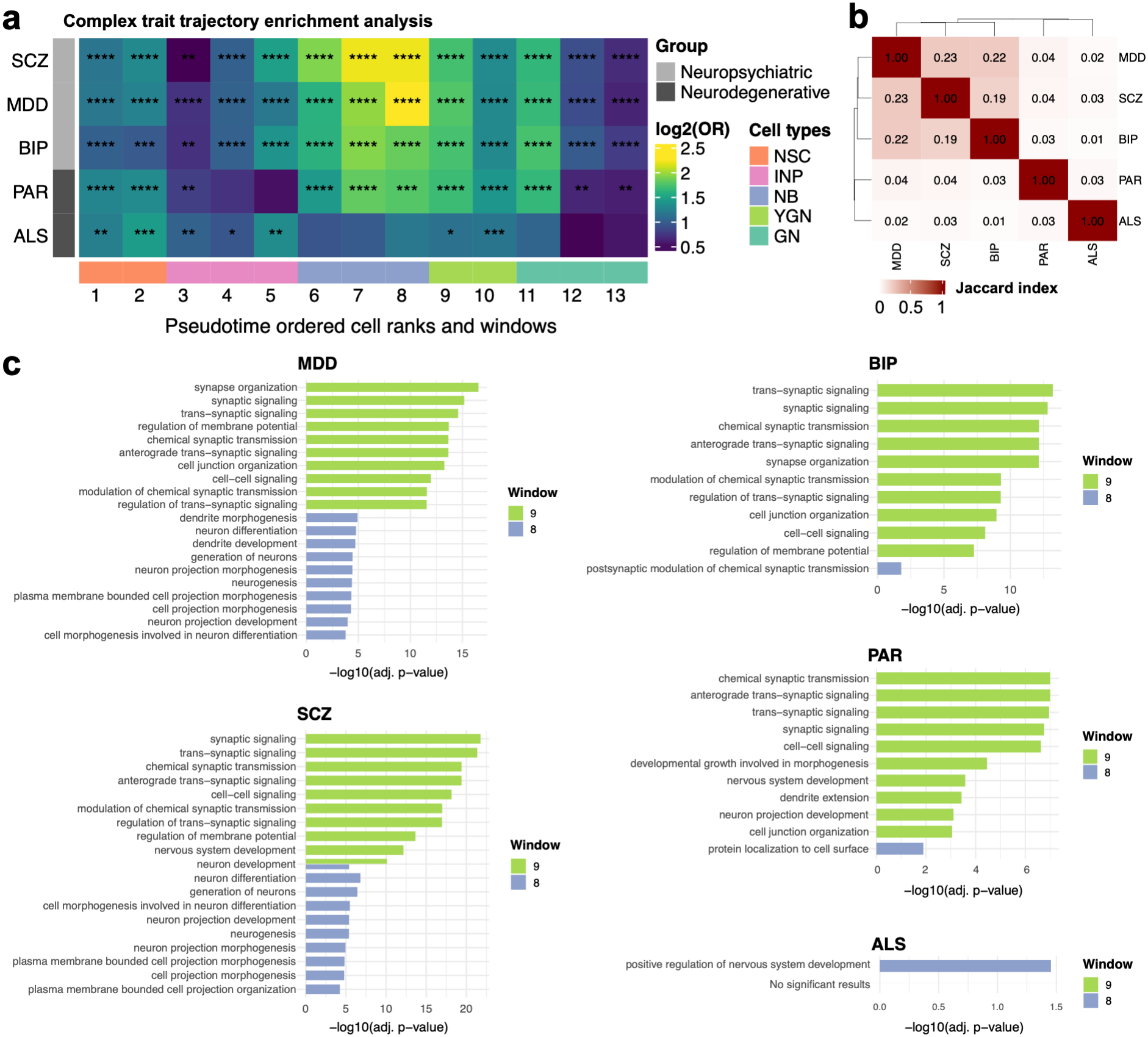
Stage specific putative genetic risk in psychiatric and neurodegenerative complex traits. **a)** Trait trajectory enrichment analysis of psychiatric and neurodegenerative complex traits using all of their corresponding genetically associated genes, and **b)** their gene list overlaps. **c)** Top 10 significant biological processes, terms are ranked by adjusted p-value from the ordered g:Profiler analysis of genetically associated genes among DEGs in windows 8 and 9 from a). p.adj < 0.05 = *, p.adj < 0.01 = **, p.adj < 0.001 = ***, and p.adj < 0.0001 = ****.

For all the MDD-associated genes found among DEGs in pseudotime window 8, we performed functional enrichment analysis and found that more than a third of the genes (38.6%, 17 of 44) were also associated with neurogenesis (Supplementary Fig. 4a, b, Supplementary Table 7). When comparing across all pseudotime windows for NB and YGN, four neurogenesis associated genes were unique to pseudotime window 8, *NCAM1*, *NAV2, PHACTR1* and *CCDC88A* (Supplementary Fig. 4c, Supplementary Table 7). We find *NCAM1* to be particularly noteworthy since previous studies have linked the polysialylated form of neural cell adhesion molecule (PSA-NCAM) to neural plasticity and depression^36^.

Together, these results indicate that putative genetic risk for depression has the most pronounced enrichment during the transition from neuroblasts to young granule neurons, coinciding with a shift from neurogenesis-related to synaptic signaling-related programs.

Stage specific putative genetic risk for neuropsychiatric and neurodegenerative complex traits in the hippocampus

We next asked whether the stage–specific patterns of putative genetic risk seen in depression extend to other neuropsychiatric and neurodegenerative complex traits, several of which are associated with altered adult hippocampal neurogenesis^10^ ^37^. Testing trait-associated genes in healthy childhood tissue isolates putative genetic contributions from disease state, providing a baseline for cellular susceptibilities that may later contribute to hippocampal dysfunction in adulthood.

For the neuropsychiatric traits bipolar disorder (BIP) and schizophrenia (SCZ), enrichment patterns were largely concordant, with pronounced signals at the NB–YGN transition in late NB (Fig. 3a, Supplementary Table 6). A previous study^10^ points more broadly to pathophysiological effects on NSC, NB, immature neurons, and vascular impairments. In SCZ, we observed the most pronounced enrichments in NB and YGN, and weaker effects in both NSC and endothelial cells. In BIP, we observed enrichment in NB, YGN, NSC but not in endothelial cells (Fig. 3a, Supplementary Tables 1 and 6). The broadly shared enrichment patterns across these neuropsychiatric traits are consistent with previous reports^38^ and are reflected in the Open Targets gene sets used for enrichment analysis, which show gene overlap among neuropsychiatric—but not neurodegenerative—traits (Fig. 3b). Further characterization of biological processes at the NB–YGN transition in windows 8 and 9 (Fig. 3c) for all trait-associated genes that were also DEGs, found neurogenesis emerging as a prominent biological process for MDD and SCZ, consistent with previous evidence linking neurogenesis to both diseases^11,39^. For the neurodegenerative traits, Parkinson’s disease (PAR) and amyotrophic lateral sclerosis (ALS), enrichment patterns were more heterogeneous along the granule cell lineage. PAR showed pronounced enrichment at the NB–YGN transition, whereas ALS showed its strongest enrichment in NSCs (Fig. 3a). These patterns showed additional similarities, and differences, with a previous study^37^ reporting pathophysiological effects in early adult neurogenesis stages, microglia, astrocytes, and capillaries. E.g., we observed enrichment in astrocytes for both PAR and ALS, but only enrichment in immune cells for PAR and in endothelial cells for ALS. (Fig. 3a, Supplementary Tables 1 and 6).

Overall, these results reveal that developmental stage–specific putative genetic risk shows both shared and trait-specific patterns across neuropsychiatric and neurodegenerative disorders, providing a framework to begin disentangling the genetic contributions from downstream pathophysiological effects in the hippocampus. While neuropsychiatric traits converge on the NB–YGN transition, neurodegenerative traits exhibit more heterogeneous enrichment, suggesting that cellular susceptibility is shaped by both disorder type and developmental stage.

### Radiocarbon dating reveals a subpopulation of depressed adults with lifelong reduced hippocampal neurogenesis

To determine whether depression is associated with long-term differences in hippocampal neuron generation across life, we used bomb-pulse ^14^C retrospective birth-dating, which provides an integrated measure of neuron generation over an individual’s lifetime^31^. This method exploits the sharp rise and subsequent decline in atmospheric ^14^C levels caused by nuclear bomb tests during the Cold War. ^14^C reacts with oxygen to form ^14^CO2, which is taken up by plants in photosynthesis and enters the food chain, resulting in atmospheric ^14^C levels at any given time being reflected in the human body. ^14^C is incorporated into genomic DNA during cell division, providing a date mark of when cells were born^31^. If new cells are generated at any time postnatally, the measured ^14^C concentration will deviate from that at birth (Fig. 4a). In contrast, if a cell population does not generate new neurons postnatally, its genomic ^14^C concentration reflects the atmospheric level at the time of birth of the individual (Fig. 4b), as seen in cortical neurons^40^ (Supplementary Fig. 5d).

**Figure 4.**
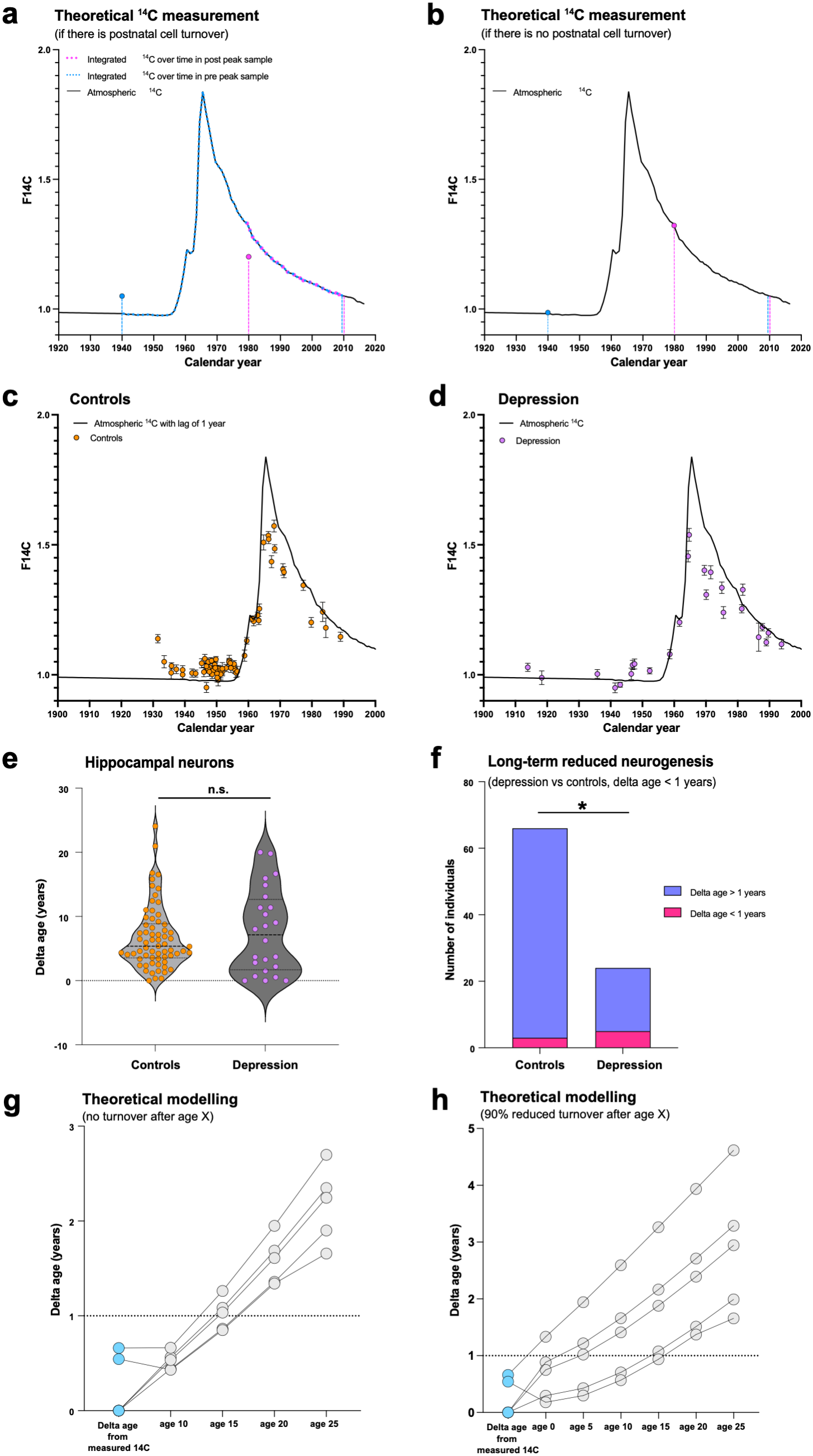
Carbon-14 dating of adult human hippocampus indicates severely reduced neurogenesis from early life in depression subpopulation. <u>a-b)</u> Theoretical ^14^C measurements in individuals born before (blue) or after (pink) the atmospheric ^14^C peak, assuming either (a) postnatal cell turnover or (b) no postnatal cell turnover. With postnatal turnover, changing atmospheric ^14^C concentrations are incorporated into the genomic DNA of newly generated cells, resulting in measured ^14^C levels that deviate from those at the individual’s birth. In the absence of postnatal turnover, genomic ^14^C reflects the atmospheric concentration at birth. Dashed lines indicate dates of birth and death. c-d) Measured ^14^C concentrations in hippocampal neurons from (c) controls and (d) individuals with a history of depression, plotted according to year of birth. e) Modelled delta age (chronological age - mean neuronal cell age) in controls and individuals with a history of depression. Delta age did not differ significantly between groups (p = 0.9242, Mann-Whitney U test). f) Distribution of individuals with delta age >1 year or <1 year in the control and depression groups. Individuals with delta age <1 year were significantly overrepresented in the depression group (p = 0.0291, two-sided Fisher’s exact test). g-h) Theoretical modelling of delta age for individuals in the depression group with observed delta age <1 year, assuming (g) complete cessation of neurogenesis or (h) a 90% reduction in neurogenesis beginning at the indicated ages. For most individuals, even these severe reductions beginning at age 15 or later resulted in predicted delta age values >1 year. Thus, within the assumptions of the model, the observed very low delta age values are most consistent with substantially reduced neurogenesis beginning before adolescence/adulthood.

Here, we re-examined the cohort previously described in Spalding et al.^4^ and Alkass et al.^32^ and extended it with retrospective birth dating of additional samples (total n = 112, see Supplementary Table 8). Based on comprehensive review of medical, police and national registry records, we categorized individuals into three groups: (i) the control group (n=69) included healthy controls (n=28) and individuals with alcohol or cocaine abuse (n=41) who we previously have demonstrated show no significant difference in neurogenesis compared with a healthy control group^32^; (ii) the depression group (n=25) comprised individuals with a documented history of a single major depressive episode (MDE, n=12) or recurrent depressive episodes (RDD, n=13); (iii) the “other” group (n=18) comprised individuals with mixed substance use, other psychiatric diagnoses, or insufficient data for classification (Fig. 4c-e, Supplementary Fig. 5). We also measured ^14^C in DNA of the non-neuronal cell population, mainly comprised of glial and endothelial cells, and modelled cell turnover, finding no significant differences between the groups (Supplementary Fig. 7, Supplementary methods). ^14^C concentrations cannot be compared directly between individuals, as they depend on when each individual was born and died relative to the ^14^C curve. We therefore applied mathematical modelling as described by Spalding et al.^4^ and further developed in Alkass et al.^32^ (see Supplementary Methods and Supplementary Fig. 6). Our data were best explained by a model in which adult neurogenesis declines with age through a reduction of the renewal fraction with time (Supplementary Fig. 8a-f, Supplementary table 11). This specific model was not explored in Spalding et al.^4^ but was identified as the best-fitting model in Alkass et al.^32^

Based on this model, we estimated individual turnover rates (% renewed cells per year) for each sample. Turnover rates in this larger dataset were comparable to those that were previously reported in Spalding et al.^4^ (Supplementary Fig. 8g). The median annual turnover rate within the renewing fraction was 2.33% (95% CI: 1.97-3.53). Assuming this annual turnover rate together with an age-dependent decline in the renewing fraction, we estimate that approximately 570-1100 new neurons generated per day in each hippocampus at age 20, approximately 400-910 per day at age 50 and approximately 370-890 per day at age 70. These estimates assume 18 million, 16.8 million, and 15.7 million dentate gyrus neurons at ages 20, 50, and 70, respectively, based on our model which uses stereological data as a prior^41–45^ (see Supplementary Methods and Supplementary Table 13). These estimates are consistent with the approximately 700 new neurons per day previously reported by Spalding et al.^4^

Individual turnover estimates depend strongly on the fraction of renewing cells and the age of the individual and can therefore vary considerably with model parameter settings. Average neuronal cell age provides a more cumulative measure of cell turnover that is less sensitive to small differences in these parameters. We therefore modelled the average neuronal cell age and calculated the difference between each individual’s chronological age and mean neuronal cell age (delta age = age – cell age) (Supplementary Fig. 8h). Delta age reflects the degree of neuronal renewal, with smaller values indicating less renewal.

We modelled delta age as a function of age, diagnostic group and their interaction using multiple linear regression. The overall model was not significant (F(5, 97) = 2.14, p = 0.067, R² = 0.10), but a nominally significant age × “other”-group interaction (β = 0.231, p = 0.017) suggested that the relationship between age and delta age may differ in the “other” group relative to controls (Supplementary Table 15). There was no significant difference in delta age between the depression group and controls (p= 0.9242, Mann-Whitney T test, Fig. 4e). Median delta age was 5.4 years in the control group and 7.1 years in the depression group. However, the distribution of individuals with very low delta age differed between groups. The proportion of individuals with very little postnatal neurogenesis (delta age < 1 years) was significantly higher in the depression group than in controls (depression group: 20.83% [5/24], control group: 4.55% [3/66], p =0.0291, two-sided Fisher’s exact test, Fig. 4f), suggesting the presence of a subgroup of the individuals with a history of depression with very low or undetectable neurogenesis. There was no significant correlation between delta age and duration of depression or antidepressant use, factors that could contribute to differences in adult neurogenesis^46–48^ (Supplementary Fig.9).

We next asked whether the very low delta age observed in these individuals could be explained by a reduction in neurogenesis arising during adulthood. We modelled complete cessation of neurogenesis, or a 90% reduction in neurogenesis, beginning at ages 5, 10, 15, 20 and 25 years. Even these extreme reductions in neurogenesis failed to generate delta age values below 1 year when initiated at age 15 or later (Fig. 4g-h). Thus, within the assumptions of the model, the very low delta age values observed in this subgroup are most consistent with substantially reduced neurogenesis beginning early in life.

## Discussion

During recent decades, models of depression have expanded from monoamine deficiency to include altered neuroplasticity, in which neurogenesis may play an important role^11,49^. Hippocampal alterations are among the most consistently reported structural findings in depression^5–7^, yet whether these reflect disease pathophysiology, treatment, or pre-existing vulnerability remains unclear. Here, we identified a putative genetic risk window for depression along the early postnatal neurogenic trajectory in the human hippocampus. Model-based analyses of ¹⁴C birth-dating data in adults suggested that exceptionally low cumulative neurogenesis, most consistent with a reduction beginning early in life, was 4.5-fold more frequent in individuals with a history of depression than in controls. This suggests that a lifelong reduction of adult neurogenesis is relevant for the risk of developing depression. Although these data cannot establish a precise mechanism by which reduced neurogenesis may contribute to depression pathology, we propose a hypothesis in which genetic risk for depression may influence neuronal maturation from early childhood throughout life in a subset of individuals, with possible consequences for mental health in adulthood.

By integrating trait-associated gene sets with snRNA-seq profiles from the childhood hippocampus, we found that depression-associated genes were enriched in developing neuronal populations, with the strongest enrichment at the NB-YGN transition. This stage involves cell-cycle exit, morphological maturation, and the initiation of synaptic contacts that contribute to hippocampal circuit formation^50^. These findings suggest that putative genetic susceptibility may preferentially implicate neuronal maturation and integration, rather than being restricted to early progenitor maintenance, refining models that emphasize generalized reductions in neurogenesis.

The depression-associated expression programs also shifted along the granule cell lineage, from neurogenesis-related functions at earlier stages towards synaptic signaling at later stages. This progression suggests that depression-associated genes are linked to distinct functional states during neuronal development, providing a potential route through which genetic susceptibility could influence neuronal maturation and connectivity.

Applying the same framework to other neuropsychiatric and neurodegenerative traits revealed both convergence and divergence in hippocampal vulnerability. Neuropsychiatric disorders—including MDD, BIP, and SCZ—showed broadly concordant enrichment patterns, with putative genetic risk peaking at the NB–YGN transition. This convergence suggests shared susceptibility across psychiatric disorders at the level of early postnatal neurogenesis. In contrast, neurodegenerative traits showed more heterogeneous patterns, indicating that their associated genetic susceptibility may involve different cellular populations and developmental stages.

Differences between our childhood genetic enrichment patterns and cell-type alterations in adult postmortem studies^10,37^, may reflect the distinction between genetic susceptibility and downstream pathophysiological processes that develop over the disease course. By examining control tissue from early postnatal cases, our approach characterizes putative genetic associations independent of disease state, treatment, or chronic stress exposure. Notably, a recent adult MDD study found altered neurogenic progression, with more neural stem cells and fewer neuroblasts, accompanied by reduced stage-associated signatures in neuroblasts^11^. Although their neuroblast population does not directly correspond to our NB–YGN transition, this finding is of interest given that MDD-associated genetic risk was most pronounced at this transition in our childhood trajectory. Together, these findings suggest that early postnatal genetic susceptibility and adult disease-associated alterations may converge on neuronal maturation at distinct stages of life.

The stage-specific enrichment we observed may help explain some of the heterogeneity in depression. It is possible that only a subset of individuals carries a sufficient genetic burden that affects hippocampal neurogenesis during development. This could explain why we observed reduced neurogenesis in only a subpopulation of depressed patients using ^14^C retrospective birth-dating. If confirmed in larger cohorts, this heterogeneity could inform efforts to identify biologically defined subgroups and, ultimately, guide the development of targeted interventions.

Although we detected no significant difference in cumulative hippocampal neuron generation between the depression and control groups overall, individuals with very low or undetectable postnatal neurogenesis were overrepresented in the depression group. Modelling indicated that such low delta age values could not be explained even by severe reductions in neurogenesis beginning after age 15, suggesting that the underlying difference may be established earlier in life. This is further supported by two individuals with delta age below 1 year who were born after the atmospheric ^14^C peak, when the method is most sensitive to cell generation in early life.

Because ^14^C retrospective birth-dating captures cumulative cell turnover across the human lifespan, it is well suited to detecting such long-term changes but less sensitive to changes over shorter periods. Antidepressants increase adult neurogenesis in animal models^46–48^, where some of their behavioural effects depend on it^51^, and antidepressant exposure has been associated with more neural progenitor cells in the human hippocampus^52^. Reduced neurogenesis could therefore be restored, for example by antidepressant treatment. In our study, delta age did not correlate with the duration of either depression or antidepressant use. However, this should be interpreted with caution and short-term alterations, whether causing depressive episodes or resulting in them, cannot be excluded.

Several limitations should be acknowledged. Trait-associated gene sets provide indirect proxies for genetic susceptibility and do not establish causal mechanisms. Substantial inter-individual variability among healthy controls also limits the detection of group-level differences. Depression is clinically heterogeneous, and our sample size did not allow us to investigate whether the observed differences were associated with age at onset, recurrence, illness severity, or specific depressive subtypes. While we have gathered extensive information on patients’ medical history through thorough review of medical, police records and family interviews, other environmental factors could have influenced the cumulative neurogenesis over a lifespan, which we cannot account for. Finally, some controls with low neurogenesis may have developed depression had they lived longer, potentially affecting the observed group differences.

Future studies integrating longitudinal human data, functional perturbation experiments, and environmental exposures will be essential to determine how developmental genetic susceptibility relates to adult hippocampal function and depression onset. By linking trait-associated genes to specific cell states in the developing human hippocampus and identifying a subset of individuals with very low lifelong neurogenesis, our findings provide a framework for investigating how early developmental vulnerability may contribute to lifelong mental health outcomes.

## Material and Methods

### Human samples

We used a previously published snRNA-seq dataset of the childhood hippocampus^28^. For this snRNA-seq dataset, ambient RNA had already been removed using CellBender^53^ (2.0), filtered for nuclei with between 200 to 15.000 unique genes, and with less than 20% mitochondrial gene content. Doublets had been identified using Solo^54^ (1.3) and annotated as such in the metadata from the authors.

For ^14^C analysis previously published data from Spalding et al.^4^ and Alkass et al.^32^ (neurons n=92, non-neurons n=99) was combined with newly analysed samples (neurons=21, non-neurons n=28) collected from deceased donors subjected to forensic autopsy at the Department of Forensic Medicine in Stockholm (KI donatum) and Miami Brain Endowment Bank after obtained consent. Previously published ^14^C analysis of cortical neurons was taken from Yeung et al.^55^ (n=24). Consent was either obtained from the Swedish donation registry or from next-of-kin.

Psychiatric diagnoses were assessed retrospectively by a specialist in psychiatry (ML) using ICD-based diagnoses recorded in the Swedish National Patient Register as the primary source. Information on prescribed psychiatric medications was obtained from the Swedish Prescribed Drug Register and medical records. These data were supplemented by medical records, police and forensic autopsy reports, and structured interviews with next of kin to establish a comprehensive psychiatric history and diagnostic classification. The final diagnostic classification was based on an integrated clinical assessment of all available information.

Ethical permission for this study was granted by Regional Ethics Committee of Sweden (EPN Dnr 2010/313-31/3 and 2018/689-32).

### Pre-processing and clustering of childhood hippocampus snRNA-seq data

The snRNA-seq data from the childhood hippocampus (6 subjects ages 0-5) were initially randomly subsampled to a maximum of 300 cells per cell type. Nuclei previously identified as doublets were excluded from the analysis, and genes with less than 10 UMI’s were filtered out. Using Seurat^56^ (5.3.0), the subsampled snRNA-seq data from the childhood hippocampus were normalized with *NormalizeData*, variable genes were identified by *FindVariableFeatures*, followed by scaling of data *ScaleData*, and principal component analysis *RunPCA.* The donor-associated variation was reduced for all 50 PCA components using Harmony^57^ (1.2.4) with *RunHarmony*. Finally, we computed a t-SNE embedding with *RunTSNE* using the top 30 harmonized PCA components.

### Trait enrichment in the childhood hippocampus

For trait enrichment analysis across all cell types from the childhood hippocampus, we used STEAM^35^ (0.1.0). To reduce data sparseness, MetaCells were generated within each cell type based on expression similarity using *generate_metacell_clusters* and data were aggregated into MetaCells with *aggregate_metacells*. For calculation of upregulated DEGs, we used Seurat^56^ (5.3.0) where MetaCells were first normalized with *NormalizeData*, and DEGs determined using *FindAllMarkers* with settings: only.pos = TRUE, min.pct = 0.25 and logfc.threshold = 0.25. Only significant DEGs were used for downstream analysis using an adjusted p-value cutoff at 0.05. We used ranked trait gene lists from Open Targets^22^ (Supplementary Table 1), which scores were only weighted based on genetic associations. To empirically identify a top set of trait genes, we first normalized the MetaCells using Seurat’s^56^ (5.3.0) *SCTransform*. Then we generated cell type specific null distribution gene set scores with the STEAM^35^ (0.1.0) function *generate_permutation_matrix* with permutation_nr = 10.000 for random gene lists of size 50 and 3 parallel workers. We then used the ranked trait gene lists to create overlapping sliding window genes sets of size 50 with *generate_sliding_windows*, calculating a gene set score for each with Seurat’s^56^ (5.3.0) *AddModuleScore* and comparing these against the previous generated null distribution per cell type. Guided by the trait gene set scores for each window, when observing increased signal among a set of top windows, a trait specific empirical selection of a top set of genes were made. We then calculated enrichments based on overlap between the upregulated DEGs for each cell type and either all or the top genetically associated trait genes using a one-sided Fisher’s exact test, *fisher.test*, and adjusting for multiple testing with Bonferroni controlling the family-wise error rate at 0.05, *p.adjust*, at the level of number of cell types tested.

### Pre-processing for pseudotime and trajectory analysis of granule cell lineage

All granule lineage cells, except GN, contained less then 300 nuclei. Due to the large GN population in the original dataset (n=19.924), a separate analysis on only the GN nuclei was first undertaken to identify any population heterogeneity, and which nuclei to subset from. Using Seurat^56^ (5.3.0) and starting from all cell types, genes with less than 10 UMI’s were filtered out before subsetting to only the GN nuclei. The dataset was then normalized with *NormalizeData*, variable genes identified by *FindVariableFeatures*, data were scaled *ScaleData* and PCA computed using *RunPCA*. All 50 PCA components were then batch corrected at the sample level using Harmony^57^ (1.2.4) with *RunHarmony*. A diffusion map was generated with destiny^58^ (3.22) using *DiffusionMap* of all 50 harmonized PCA components, and diffusion pseudotime (DPT) was calculated with the *DPT* function. This revealed two larger GN populations, one with early (DPT < 4) and one with late DPT (DPT >= 4). After having computed a t-SNE with *RunTSNE* using the top 20 harmonized PCA components, we observed strong patient batch effects among the late DPT GNs, but not the early DPT GNs, and decided to exclude the late DPT GN cells from downstream analysis. The early GN population was randomly subsampled to a maximum 3oo nuclei and merged with the remaining granule lineage cells. The same analysis steps were repeated, and an additional 9 GN outliers were identified and removed with a DPT above 10. After all outliers had been removed, the same workflow was performed, except that this time only the top 10 harmonized PCA components were used to calculate the *DiffusionMap*.

### Complex trait trajectory enrichment analysis of granule cell lineage

Once DPT has been calculated for all cells, two different strategies of ranking the cells were employed: unsupervised or semi-supervised. For unsupervised ranking, cells were directly assigned a ranking based on DPT. In the semi-supervised approach, cell types were initially ordered by their global DPT positions and subsequently arranged according to their known lineage relationships, while preserving the internal pseudotime ranking within each cell type. A new global pseudotime ranking was then assigned across the entire lineage, i.e., ordered cell ranks. To test the effects of reducing data sparseness, MetaCells forming aggregates of multiple cells were also generated based on cells pseudotime ranking. All pseudotime ranked cells/MetaCells were subsequently divided into similarly sized non-overlapping windows, either prioritizing a uniform size sliding across the lineage or stratified within each cell type. DEGs between pseudotime windows were calculated using Seurat^56^ (5.3.0) using *FindAllMarkers* with settings: only.pos = TRUE, min.pct = 0.25 and logfc.threshold = 0.25, and only significant DEGs were used for downstream analysis using an adjusted p-value cutoff at 0.05. We used ranked trait gene lists from Open Targets^22^ (Supplementary Table 1), and to empirically identify a top set of trait genes, we first used STEAM‘s^35^ (0.1.0) function *generate_sliding_windows to* create overlapping sliding window gene sets of size 50, and calculated gene set scores across all cells in the granule lineage for each with Seurat’s^56^ (5.3.0) *AddModuleScore.* The trait gene set scores were plotted along pseudotime. To quantify the expression pattern, we calculated a pattern score based on the maximum value of the coefficient of determination, R^2^, from two types of fits: a linear regression model, *lm*, and a local polynomial regression fitting, *loess*. The resulting pattern score ranges from 0 to 1, with higher scores indicating a more pronounced linear or non-linear expression pattern. This score was then used to guide the selection of the topmost relevant trait genes for downstream analysis. Enrichment was then calculated based on the overlap between the upregulated DEGs for each pseudotime window and the top genetically associated trait genes using a one-sided Fisher’s exact test, *fisher.test*, and adjusting for multiple testing with Bonferroni controlling the family-wise error rate at 0.05, *p.adjust*, at the level of number of pseudotime windows tested.

### Gene-gene correlation and functional enrichment analysis

Spearman correlations between genes were calculated in R (4.5.0) with *cor*, and heatmaps build using the ComplexHeatmap^59^ (2.24.1) function *Heatmap*. Gene set scores for each dendrogram cluster were calculated using Seurat’s^56^ (5.3.0) *AddModuleScore.* The functional enrichment analysis of each dendrogram cluster was performed with g:Profiler2^60^ (version 0.2.3, Ensembl 113), using *gost* and unordered query, the accompanying g:SCS method for multiple testing correction, and adjusted p-value threshold set to 0.05. For functional enrichment analysis of trait associated genes, genes were ordered according to smallest adjusted p-value among DEGs and *gost* was run using an ordered query to assess preferential concentration of biological process genes toward the top of the ranked list.

### Radiocarbon dating

Radiocarbon dating was performed as previously described^4^. Briefly, the hippocampal dentate gyrus (DG) and cornu ammonis regions (CA1-4) were dissected and stored at - 80°C until further processing. Nuclei were isolated by gradient centrifugation as previously described^4^. Neuronal and non-neuronal nuclei were separated and collected by fluorescent-activated cell sorting (FACS) using the NeuN marker for neuronal nuclei as previously described (ref 31). DNA extraction and accelerator mass spectrometry were performed according to previously described protocols^4^. The mathematical modelling strategy was performed as described in Alkass et al.^4,32,61^ (see Supplementary material).

## Data availability

The childhood hippocampus snRNA-seq dataset has previously been published^28^. All other data can be found in the accompanied supplementary data or upon request from the authors.

## Code availability

All code used to generate the figures can be found on GitHub (https://github.com/kvastad/Neurogenesis_MDD). The trait trajectory enrichment analysis is available through the STEAM R-package (https://github.com/kvastad/steamR).

## Acknowledgement

This work was funded by the following: The Swedish Research Council, ERC (ERC-2015-AdG-695096) (to J.F); the Swedish Cancer Foundation (to J.F); Knut och Alice Wallenbergs Stiftelse (to J.F); The Swedish Society for Strategic Research and the Strategic Research Programme in Stem Cells and Regenerative Medicine at Karolinska Institutet (StratRegen) (to J.F); the EMBO long-term fellowship, a Marie Sklodowska-Curie Action (to I.D.); and Hjärnfonden (to L.K.). We thank Sarantis Giatrellis and Marcello Toro for flow cytometry, and Kirsty Spalding for valuable input on our manuscript.

## Author contribution statement

Conceptualization and methodology: J.F., L.K., E.S., I.D., M.P. Methodology: L.K., E.S. Experiments: E.S, J.R. Primary analysis: L.K., E.S. Human sample clinical record review for ^14^C data: E.S, J.R, M.L. Mathematical modelling of ^14^C data: E.S and S.B Visualization: L.K., E.S. Funding acquisition: J.F., L.K., I.D. Writing – original draft: L.K., E.S., J.F. Writing – review & editing: all authors.

## Ethics declarations

The authors have no competing interests to declare.

## Notes

### Competing Interest Statement

The authors have declared no competing interest.

