## Supplementary Information for "Early Neurogenesis Disruption in the Human Hippocampus as a Putative Driver of Depression Risk"

### Corresponding author:
Jonas Frisén
Department of Cell and Molecular Biology
Karolinska Institutet
SE-171 65 Solna, Sweden
jonas.frisen@ki.se

### Supplementary Figures

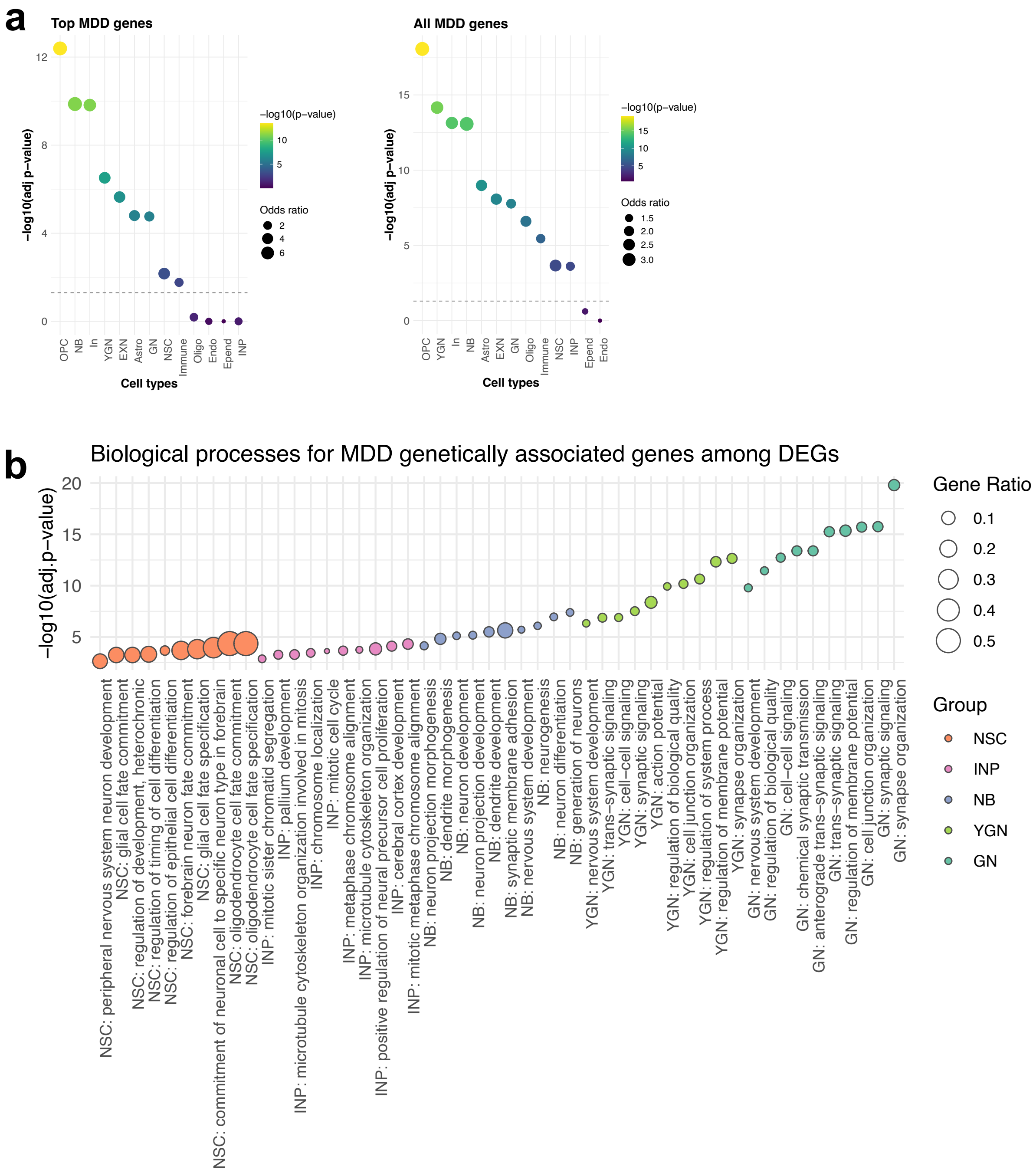



**Supplementary figure 1. MDD-associated enrichment in the childhood hippocampus. a)** MDD trait enrichment among top 150 (left) and all (right) MDD-associated genes. **b)** Functional enrichment analysis for cell types across the granule cell lineage showing the top 10 significant biological processes, terms are ranked by adjusted p-value from the ordered g:Profiler analysis, using all MDD-associated genes among the DEGs.

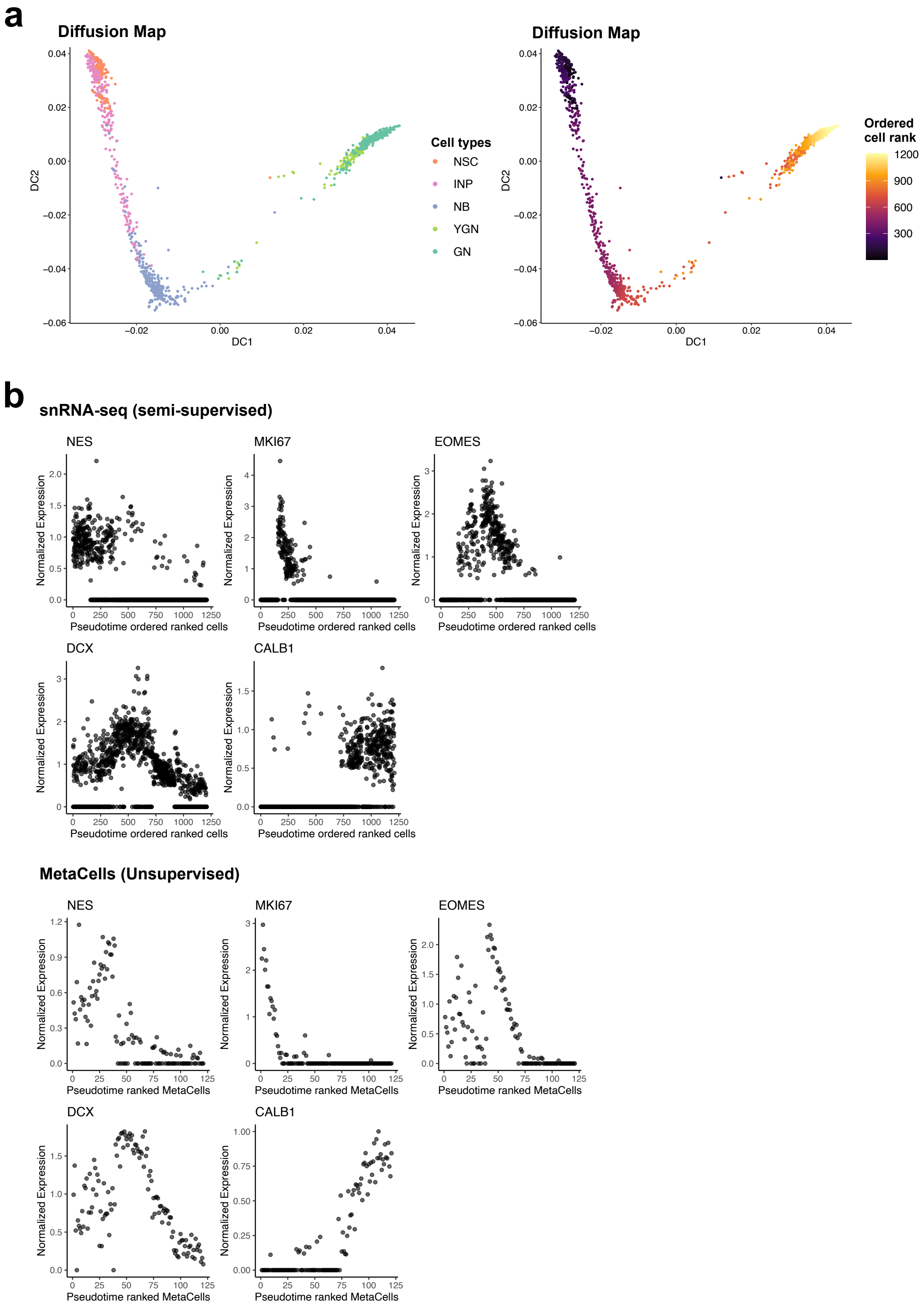


**Supplementary figure 2. Semi-supervised and unsupervised pseudotime ranking of cells. a)** diffusion map of ordered and ranked cells across the granule cell lineage (left) and ordered ranked pseudotime (right). **b)** Granule cell lineage marker genes for single cells (top) and MetaCells (bottom).

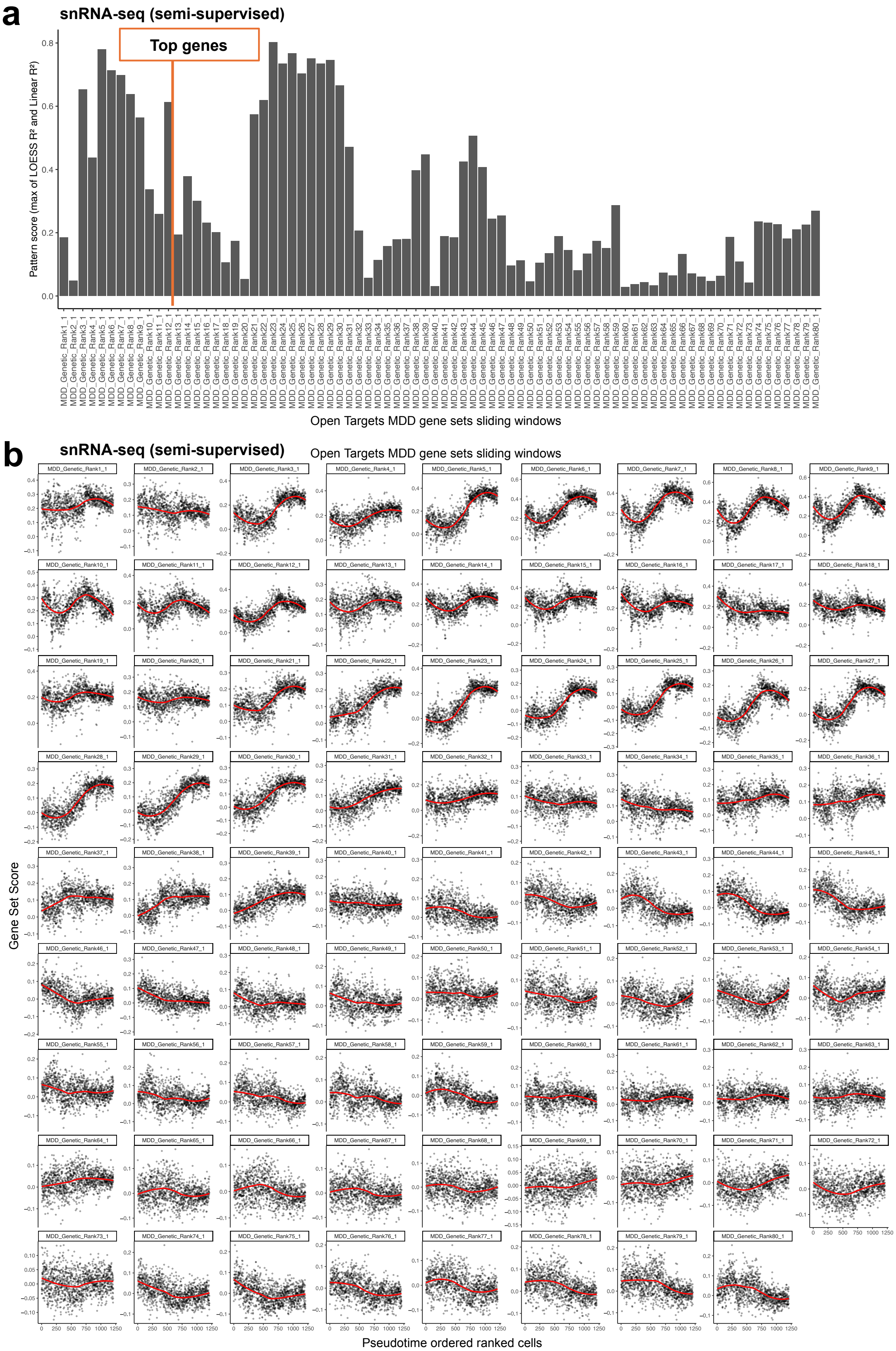

a
snRNA-seq (semi-supervised)
Top genes
Pattern score (max of LOESS $R^2$ and Linear $R^2$)
0.8
0.6
0.4
0.2
0.0
MDD_Genetic_Rank1_1
MDD_Genetic_Rank2_1
MDD_Genetic_Rank3_1
MDD_Genetic_Rank4_1
MDD_Genetic_Rank5_1
MDD_Genetic_Rank6_1
MDD_Genetic_Rank7_1
MDD_Genetic_Rank8_1
MDD_Genetic_Rank9_1
MDD_Genetic_Rank10_1
MDD_Genetic_Rank11_1
MDD_Genetic_Rank12_1
MDD_Genetic_Rank13_1
MDD_Genetic_Rank14_1
MDD_Genetic_Rank15_1
MDD_Genetic_Rank16_1
MDD_Genetic_Rank17_1
MDD_Genetic_Rank18_1
MDD_Genetic_Rank19_1
MDD_Genetic_Rank20_1
MDD_Genetic_Rank21_1
MDD_Genetic_Rank22_1
MDD_Genetic_Rank23_1
MDD_Genetic_Rank24_1
MDD_Genetic_Rank25_1
MDD_Genetic_Rank26_1
MDD_Genetic_Rank27_1
MDD_Genetic_Rank28_1
MDD_Genetic_Rank29_1
MDD_Genetic_Rank30_1
MDD_Genetic_Rank31_1
MDD_Genetic_Rank32_1
MDD_Genetic_Rank33_1
MDD_Genetic_Rank34_1
MDD_Genetic_Rank35_1
MDD_Genetic_Rank36_1
MDD_Genetic_Rank37_1
MDD_Genetic_Rank38_1
MDD_Genetic_Rank39_1
MDD_Genetic_Rank40_1
MDD_Genetic_Rank41_1
MDD_Genetic_Rank42_1
MDD_Genetic_Rank43_1
MDD_Genetic_Rank44_1
MDD_Genetic_Rank45_1
MDD_Genetic_Rank46_1
MDD_Genetic_Rank47_1
MDD_Genetic_Rank48_1
MDD_Genetic_Rank49_1
MDD_Genetic_Rank50_1
MDD_Genetic_Rank51_1
MDD_Genetic_Rank52_1
MDD_Genetic_Rank53_1
MDD_Genetic_Rank54_1
MDD_Genetic_Rank55_1
MDD_Genetic_Rank56_1
MDD_Genetic_Rank57_1
MDD_Genetic_Rank58_1
MDD_Genetic_Rank59_1
MDD_Genetic_Rank60_1
MDD_Genetic_Rank61_1
MDD_Genetic_Rank62_1
MDD_Genetic_Rank63_1
MDD_Genetic_Rank64_1
MDD_Genetic_Rank65_1
MDD_Genetic_Rank66_1
MDD_Genetic_Rank67_1
MDD_Genetic_Rank68_1
MDD_Genetic_Rank69_1
MDD_Genetic_Rank70_1
MDD_Genetic_Rank71_1
MDD_Genetic_Rank72_1
MDD_Genetic_Rank73_1
MDD_Genetic_Rank74_1
MDD_Genetic_Rank75_1
MDD_Genetic_Rank76_1
MDD_Genetic_Rank77_1
MDD_Genetic_Rank78_1
MDD_Genetic_Rank79_1
MDD_Genetic_Rank80_1
Open Targets MDD gene sets sliding windows
b
snRNA-seq (semi-supervised)
Open Targets MDD gene sets sliding windows
Gene Set Score
MDD_Genetic_Rank1_1
MDD_Genetic_Rank2_1
MDD_Genetic_Rank3_1
MDD_Genetic_Rank4_1
MDD_Genetic_Rank5_1
MDD_Genetic_Rank6_1
MDD_Genetic_Rank7_1
MDD_Genetic_Rank8_1
MDD_Genetic_Rank9_1
MDD_Genetic_Rank10_1
MDD_Genetic_Rank11_1
MDD_Genetic_Rank12_1
MDD_Genetic_Rank13_1
MDD_Genetic_Rank14_1
MDD_Genetic_Rank15_1
MDD_Genetic_Rank16_1
MDD_Genetic_Rank17_1
MDD_Genetic_Rank18_1
MDD_Genetic_Rank19_1
MDD_Genetic_Rank20_1
MDD_Genetic_Rank21_1
MDD_Genetic_Rank22_1
MDD_Genetic_Rank23_1
MDD_Genetic_Rank24_1
MDD_Genetic_Rank25_1
MDD_Genetic_Rank26_1
MDD_Genetic_Rank27_1
MDD_Genetic_Rank28_1
MDD_Genetic_Rank29_1
MDD_Genetic_Rank30_1
MDD_Genetic_Rank31_1
MDD_Genetic_Rank32_1
MDD_Genetic_Rank33_1
MDD_Genetic_Rank34_1
MDD_Genetic_Rank35_1
MDD_Genetic_Rank36_1
MDD_Genetic_Rank37_1
MDD_Genetic_Rank38_1
MDD_Genetic_Rank39_1
MDD_Genetic_Rank40_1
MDD_Genetic_Rank41_1
MDD_Genetic_Rank42_1
MDD_Genetic_Rank43_1
MDD_Genetic_Rank44_1
MDD_Genetic_Rank45_1
MDD_Genetic_Rank46_1
MDD_Genetic_Rank47_1
MDD_Genetic_Rank48_1
MDD_Genetic_Rank49_1
MDD_Genetic_Rank50_1
MDD_Genetic_Rank51_1
MDD_Genetic_Rank52_1
MDD_Genetic_Rank53_1
MDD_Genetic_Rank54_1
MDD_Genetic_Rank55_1
MDD_Genetic_Rank56_1
MDD_Genetic_Rank57_1
MDD_Genetic_Rank58_1
MDD_Genetic_Rank59_1
MDD_Genetic_Rank60_1
MDD_Genetic_Rank61_1
MDD_Genetic_Rank62_1
MDD_Genetic_Rank63_1
MDD_Genetic_Rank64_1
MDD_Genetic_Rank65_1
MDD_Genetic_Rank66_1
MDD_Genetic_Rank67_1
MDD_Genetic_Rank68_1
MDD_Genetic_Rank69_1
MDD_Genetic_Rank70_1
MDD_Genetic_Rank71_1
MDD_Genetic_Rank72_1
MDD_Genetic_Rank73_1
MDD_Genetic_Rank74_1
MDD_Genetic_Rank75_1
MDD_Genetic_Rank76_1
MDD_Genetic_Rank77_1
MDD_Genetic_Rank78_1
MDD_Genetic_Rank79_1
MDD_Genetic_Rank80_1
0 250 500 750 1000 1250
Pseudotime ordered ranked cells

**Supplementary figure 3. Pattern scores for MDD genes across ordered ranked pseudotime in the granule cell lineage. a)** Ranked MDD gene list pattern scores from overlapping pseudotime windows. The MDD gene list uses Open Targets ranking of genetically associated genes, and with a window size of 50 genes and overlap of 10 genes. **b)** Gene set score per overlapping sliding window in a) across the ordered ranked granule cell lineage, with a red line showing locally estimated scatterplot smoothing.

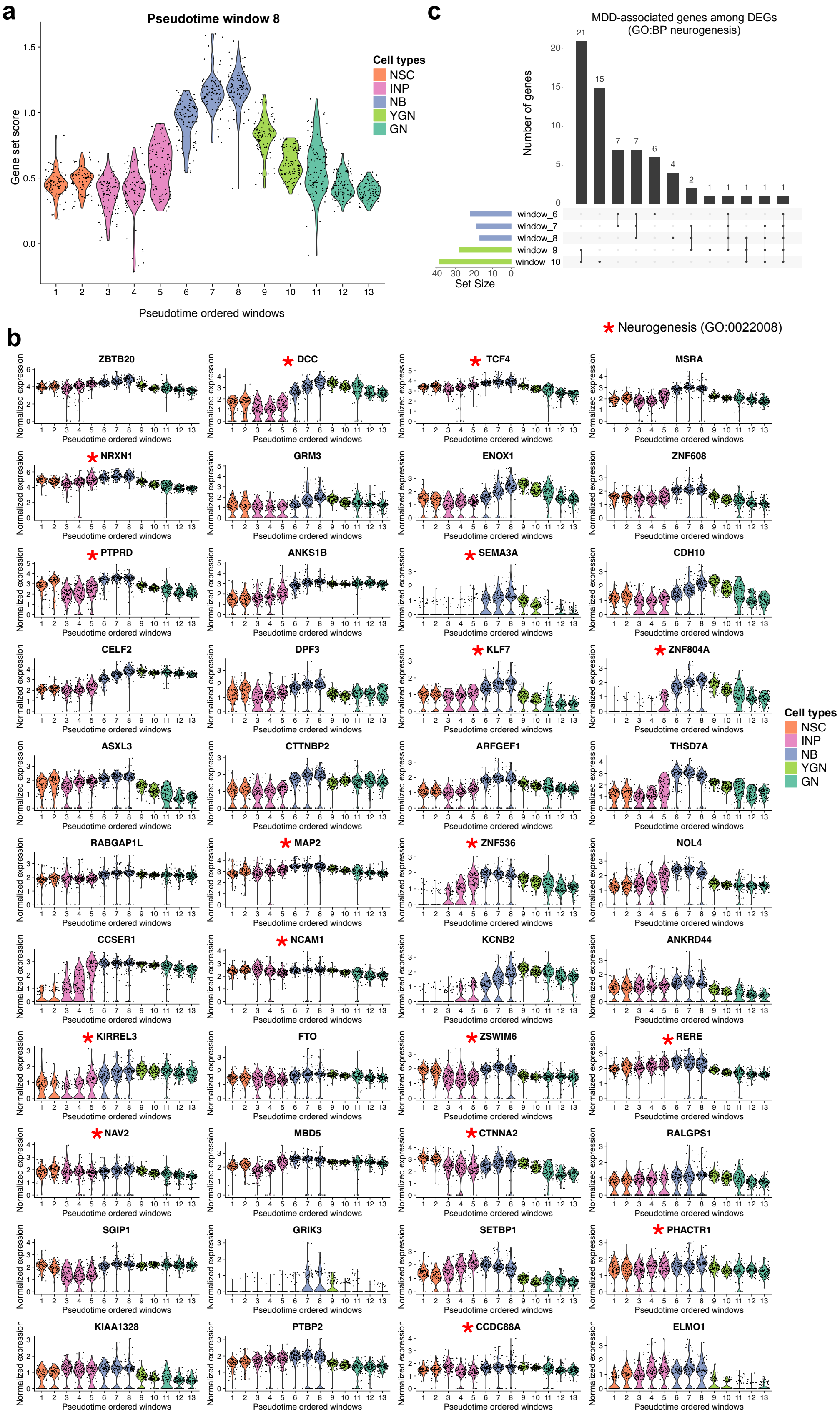

a
Pseudotime window 8
Gene set score
1.5
1.0
0.5
0.0
1 2 3 4 5 6 7 8 9 10 11 12 13
Pseudotime ordered windows
Cell types
NSC
INP
NB
YGN
GN
c
MDD-associated genes among DEGs
(GO:BP neurogenesis)
Number of genes
20
15
10
5
0
21 15 7 7 6 4 2 1 1 1 1 1
window_6
window_7
window_8
window_9
window_10
40 30 20 10 0
Set Size
b
* Neurogenesis (GO:0022008)
Normalized expression
Pseudotime ordered windows
1 2 3 4 5 6 7 8 9 10 11 12 13
ZBTB20
* DCC
* TCF4
MSRA
* NRXN1
GRM3
ENOX1
ZNF608
* PTPRD
ANKS1B
* SEMA3A
CDH10
CELF2
DPF3
* KLF7
* ZNF804A
ASXL3
CTTNBP2
ARFGEF1
THSD7A
RABGAP1L
* MAP2
* ZNF536
NOL4
CCSER1
* NCAM1
KCNB2
ANKRD44
* KIRREL3
FTO
* ZSWIM6
* RERE
* NAV2
MBD5
* CTNNA2
RALGPS1
SGIP1
GRIK3
SETBP1
* PHACTR1
KIAA1328
PTBP2
* CCDC88A
ELMO1
Cell types
NSC
INP
NB
YGN
GN

**Supplementary figure 4. MDD-associated genes and neurogenesis. a)** Gene set score for all MDD-associated genes among DEGs of window 8 for late NB, and **b)** their individual gene expression, red star indicates genes within the neurogenesis term GO:0022008. **c)** Overlap of all neurogenesis (GO: 0022008) associated genes for windows 6 to 10 covering NB to YGN cells along the granule cell lineage.

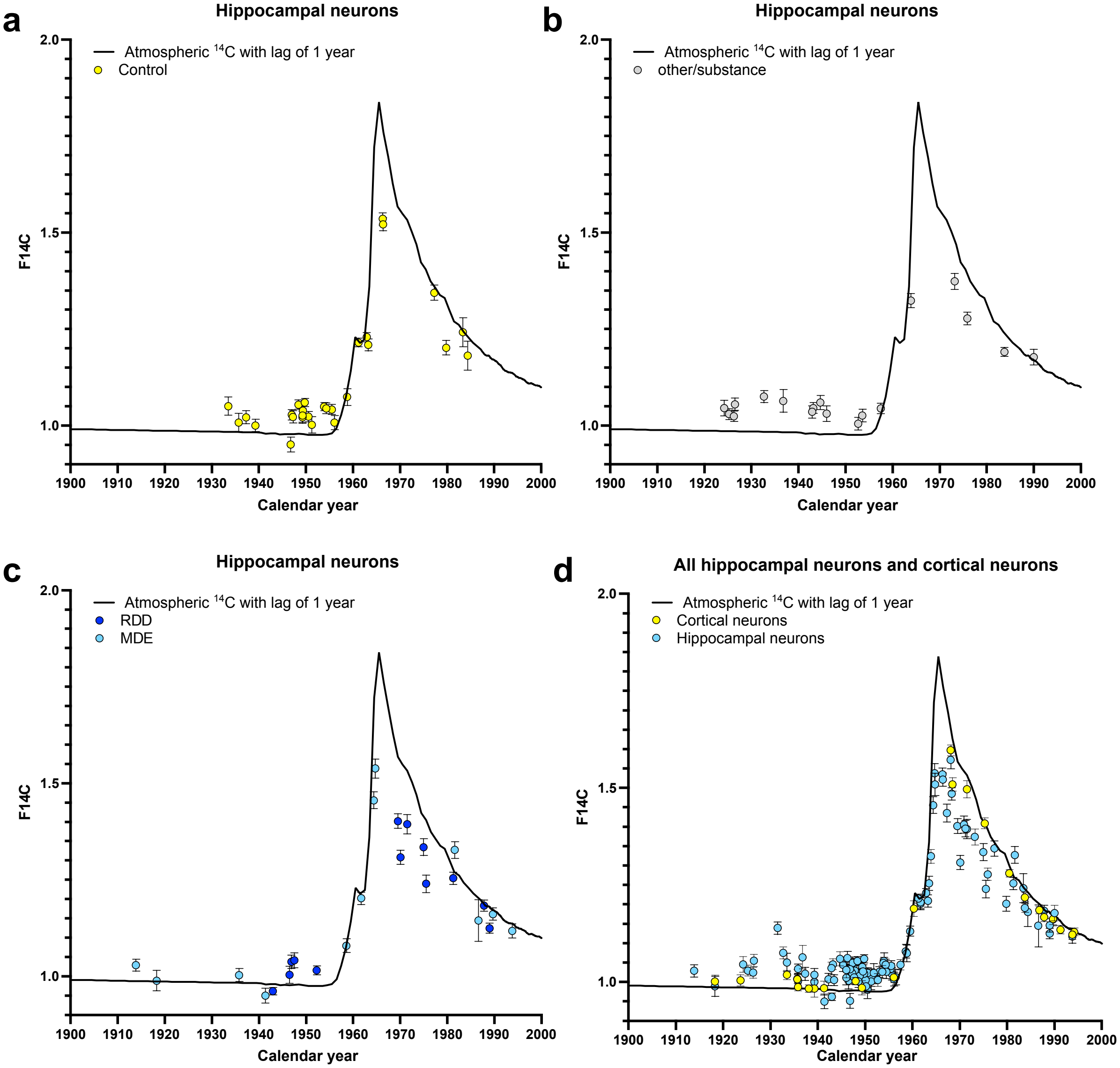


**Supplementary figure 5. Measured $^{14}C$ of genomic DNA in neuronal population.** In (a) control group, (b) others group, (c) recurrent depression disorder (RDD) and major depressive episode (MDE) that constitutes the combined depression group, and (d) all samples.

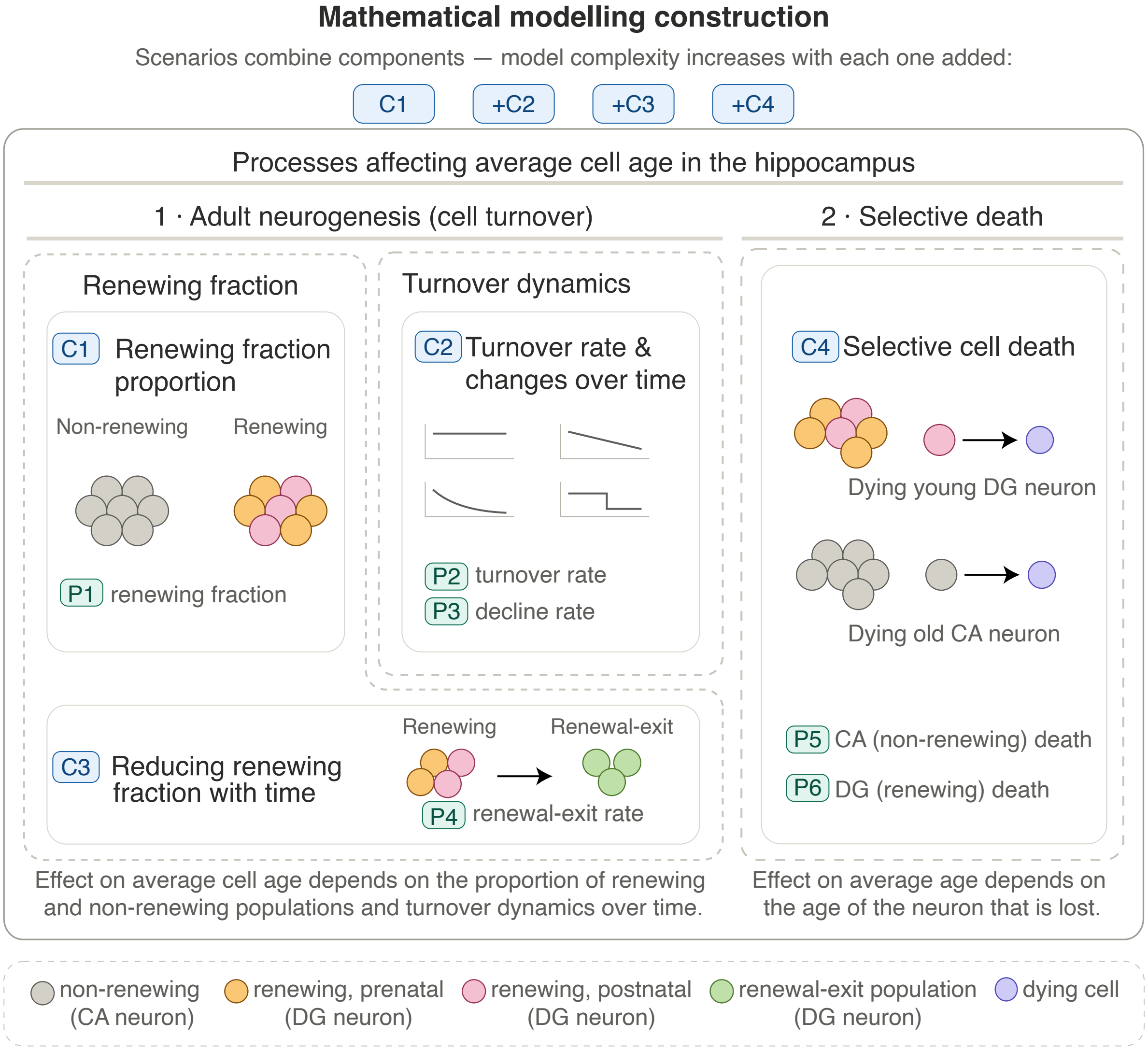


**Supplementary figure 6. Schematic of the mathematical modelling framework used to interpret $^{14}C$ data.** Scenarios are constructed by combining components, each reflecting a biological process that affects average cell age. The models are built up in complexity by sequentially adding component. Two main processes affecting average cell age in the hippocampus: (1) adult neurogenesis (cell turnover) and (2) selective cell death. Components C1-C3 capture aspects of the adult neurogenesis process: C1, the proportion of cells in the renewing fraction; C2, the turnover rate and its change over time; and C3, the reduction of the renewing fraction over time, whereby cells that previously had a probability of being exchanged, loose this property and exit the renewing pool. Component C4 describes selective cell death, the effect which depend on the age of the neurons lost: p5 captures death of non-renewing CA neurons (older cells) and P6 death of renewing DG neurons, which include younger postnatally born cells. The parameters estimated within the models are P1, renewing fraction; p2, turnover rate; P3, turnover rate decline rate; P4 renewal-exit rate; P5, CA (Non-renewing) death rate; and P6, DG (renewing) death rate.

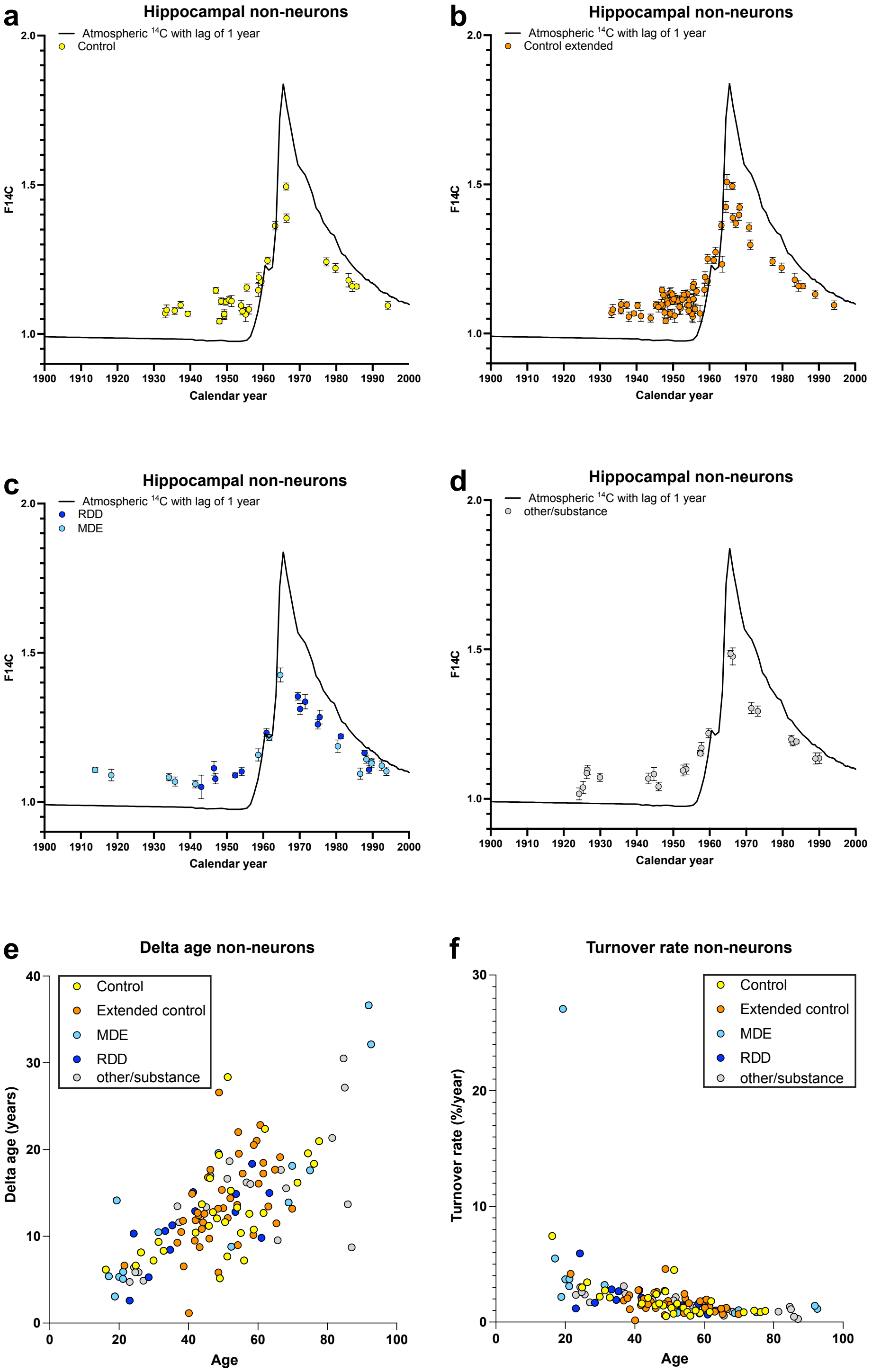



**Supplementary figure 7. Measurement and modelling of $^{14}C$ in non-neurons.** Measured $^{14}C$ of genomic DNA in non-neuronal populations in (a) healthy controls, (b) control group including individuals with alcohol and cocaine abuse, (c) recurrent depression disorder (RDD) and major depressive episode

(MDE) that constitutes the combined depression group, and (d) others. (e) Modelled turnover rate and (f) delta age with subject's chronological age.

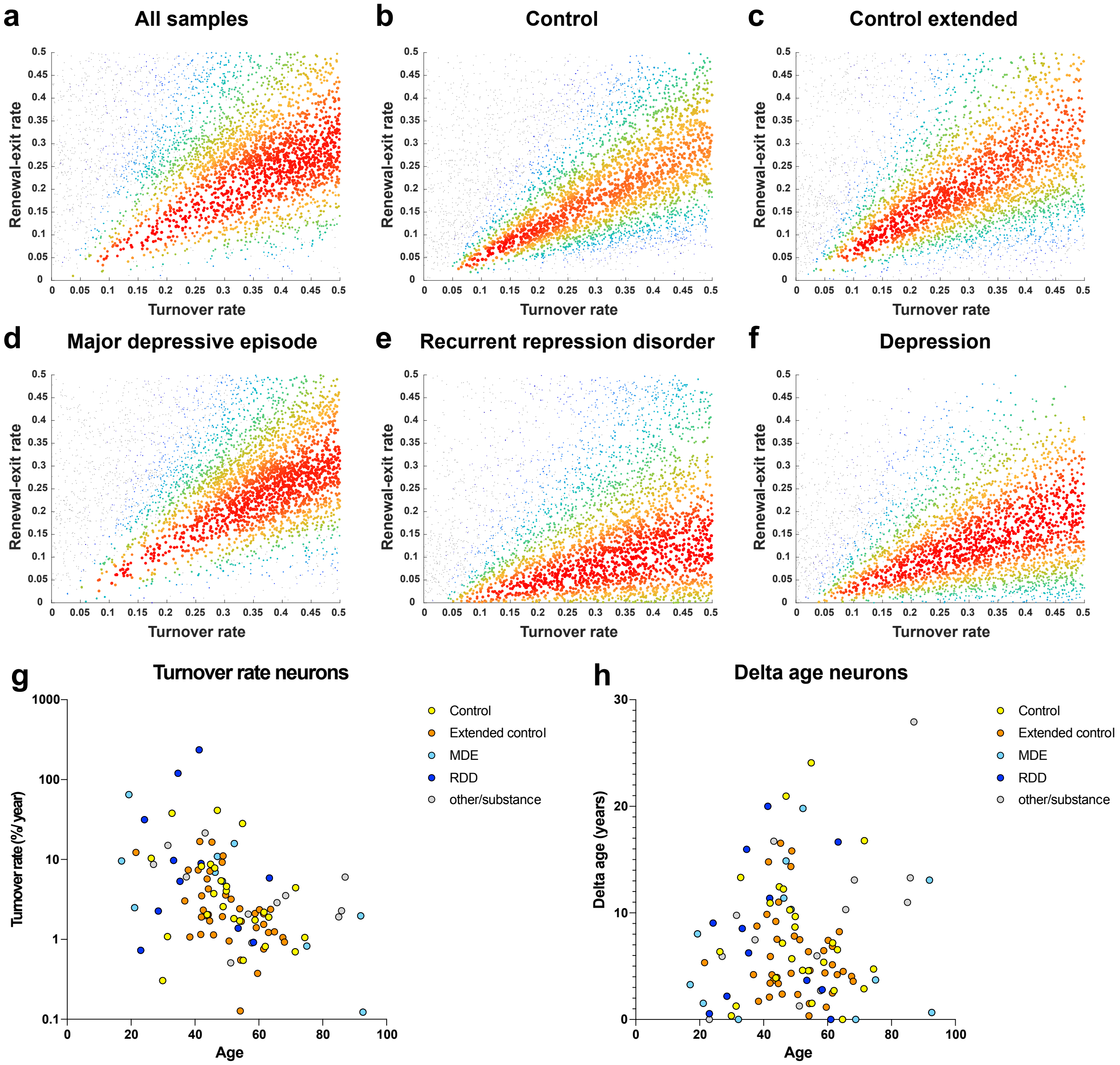


**Supplementary figure 8. Modelling of adult hippocampal neurogenesis.** (a-f) Markov-Chain Monte-Carlo simulations of scenario 11 for each group. Red colour has highest likelihood. (g) Modelled turnover rate and (h) delta age with subject's chronological age.

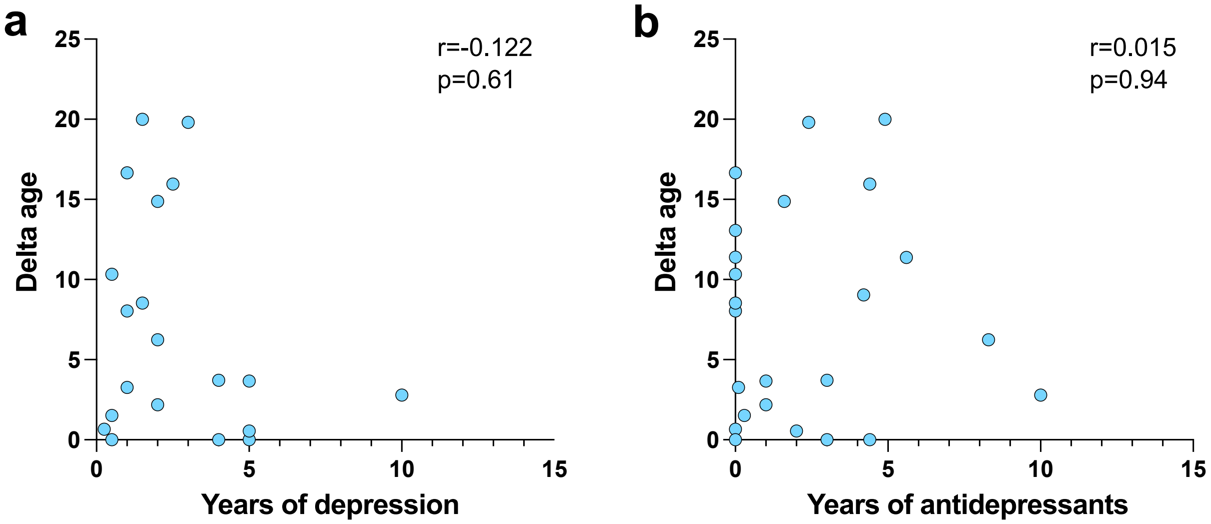


**Supplementary figure 9. Delta age correlation with clinical characteristics.** Correlation with delta age and a) years of depression and b) years of antidepressants showed no significant correlation (Spearman correlation, $p > 0.05$).

### Supplementary Tables

**Supplementary Table 1. Trait enrichment analysis of neuropsychiatric and neurodegenerative complex traits in the childhood hippocampus.** Analysis was performed on the subset of cells shown in Fig. 1. Including the ranked Open Targets gene lists, version, total number of genes in the lists, and genes used for all and top gene analysis. The enrichment analysis was based on genes present in the dataset and was performed both using all ranked genes and on the empirically identified top genes for each trait.

**Supplementary Table 2. Functional enrichment analysis among upregulated DEGs in the childhood hippocampus.** Analysis was performed on cells from the granule cell lineage shown in Fig. 1.

**Supplementary Table 3. Trait trajectory enrichment analysis using uniform non-overlapping pseudotime windows.** Analysis was performed for MDD on cells using a semi-supervised pseudotime ordering shown in Fig. 2a, b.

**Supplementary Table 4. Trait trajectory enrichment analysis using MetaCells.** Analysis was performed for MDD on unsupervised pseudotime ordering of MetaCells from MDD in Fig. 2c.

**Supplementary Table 5. Functional enrichment analysis among top MDD genetically associated genes in the granule cell lineage.** Analysis was performed using cells in Fig. 2a for the different dendrogram clusters in Fig. 2d.

**Supplementary Table 6. Trait trajectory enrichment analysis using constrained pseudotime window boundaries within cell types.** Analysis was performed for ALS, BIP, MDD, PAR and SCZ, using empirically identified top genes or all genetically associated genes in Fig. 3a.

**Supplementary Table 7. Functional enrichment analysis of DEG overlap with all trait-genes for the NB-YGN transition.** Analysis was performed for MDD in granule cell lineage windows 6 to 10 in Fig. 3a, and for ALS, BIP, PAR, and SCZ in windows 8 and 9.

**Supplementary Table 8. Subjects for $^{14}C$ analysis.** Demographic table of subjects analysed.

**Supplementary Table 9. Global modelling for non-neurons.** Weights used for global fits and MCMC best fit parameters estimations and AIC values.

**Supplementary Table 10. Individual modelling for non-neurons.** Modelled annual turnover rates and delta ages for non-neurons as shown in Supplementary Fig. 7e-f.

**Supplementary Table 11. Global modelling for neurons.** Weights used for global fits and MCMC best fit parameters estimations and AIC values.

**Supplementary Table 12. Individual modelling for neurons.** Modelled annual turnover rates and delta ages for neurons as shown in Fig. 4e, Supplementary Fig. 8g-h and supplementary Fig. 9a-b.

**Supplementary Table 13. Theoretical numbers of born neurons per day.** Modelled number of cells in DG vs CA based on stereology prior and number of cells generated per day.

**Supplementary Table 14. Theoretical modelling values for samples with delta age below 1 year.** Modelling values used for Fig. 4g-h.

**Supplementary Table 15. Statistical analysis table for analysis of $^{14}C$ data.** Full multiple linear regression analysis.

### Supplementary methods

#### Component description

The measured $^{14}C$ value reflects the cumulative incorporation of $^{14}C$ into cells during their formation. Because each cell incorporates $^{14}C$ at the time it is born, the final measured value represents an average of all cells present at collection. Therefore, the measured $^{14}C$ concentration can be interpreted as the average age of the cell population. Two main biological processes determine the average age of a cell population:

1. Cell turnover – older cells die and are replaced by newly born cells.
2. Selective cell death – cells of certain ages die without being replaced.

Both processes can change the shape of the cell age distribution over time and therefore influence the $^{14}C$ concentration. These processes can be described using partial differential equation (PDE) models, in which cell ageing, and cell birth and death rates determine how the cell age distribution evolves. Previously developed versions of these PDE models were used here, and details of the equations and model structure can be found in Bernard et al.[1] and from Alkass et al.[2]

We modelled the same 11 scenarios presented in Alkass et al. These scenarios increase in complexity and can include up to four components and six parameters (Supplementary Fig. 6):

- Component 1- Renewing fraction proportion: a renewing and a non-renewing cell fraction
  - *Parameter 1 (P1):* renewing fraction
- Component 2- Turnover rate and changes over time: the rate of cell replacement within the renewing population
  - *Parameter 2 (P2):* turnover rate (annual %).
  - Parameter 3 (p3): decline rate (the rate of turnover decline per year).
- Component 3- Reducing renewing fraction with time: in some models, the renewing fraction decreases over time

    - *Parameter 4 (P4):* renewal exit rate (the rate at which renewing cells become non-renewing).
- Component 4- Selective cell loss: age-dependent loss based on stereological data.
    - *Parameter 5 (P5):* CA (non-renewing) death rate (death of old cells only within the non-renewing fraction).
    - Parameter 6 (P6) DG (renewing) death rate (death within the renewing-exit population which includes younger postnatal cells).

These components can be combined in different ways to create biological scenarios of varying complexity, from simple turnover models to fully combined turnover-and-selective-loss models.

#### Model description:

Model 1: Assumes a renewing fraction of 100% and there is a constant annual turnover throughout life (1 parameter estimated: turnover rate).

Model 2: Assumes a renewing fraction of 100% and a linearly decreasing annual turnover throughout life (2 parameters estimated: turnover rate and turnover decrease rate).

Model 3: Assumes a renewing fraction of 100% and a non-linear decreasing turnover throughout life (2 parameters estimated: turnover rate and turnover decrease rate)

Model 4: Assumes a renewing fraction of 100% and a step-wise shut-off of annual turnover (2 parameters estimated: turnover rate and age at which turnover is set to 0)

Model 5: Assumes a constant renewing fraction and annual turnover rate (2 parameters estimated: renewing fraction and turnover rate).

Model 6: Assumes a constant renewing fraction and a linearly decreasing annual turnover throughout life (3 parameters estimated: renewing fraction, turnover rate and turnover decrease rate).

Model 7: Assumes a constant renewing fraction and a non-linearly decreasing annual turnover throughout life (3 parameters estimated: renewing fraction, turnover rate and turnover decrease rate).

Model 8: Assumes a constant renewing fraction and a step-wise shut-off of annual turnover (3 parameters estimated: renewing fraction, turnover rate and age at which turnover is set to 0).

Model 9: Assumes a fixed initial renewing fraction that is determined by stereology data. This renewing fraction decreases with age with a renewal-exit rate as cells (of any cell age) become non-renewing. There is an additional fixed selective death in the non-renewing fraction and renewal-exit population based on stereology data. Annual turnover is constant throughout life (2 total estimated parameters: annual turnover and renewal exit rate).

Model 10: Assumes a fixed initial renewing fraction that is determined by stereology data. This renewing fraction decreases with age with a renewal-exit rate as only postnatal cells become non-renewing. There is an additional fixed selective death in the non-renewing fraction and renewal-exit population based on stereology data. Annual turnover is constant throughout life (2 total estimated parameters: annual turnover and renewal exit rate).

Model 11: Assumes a fixed initial renewing fraction that is determined by stereology data. This renewing fraction decreases with age with a renewal-exit rate as only prenatal cells become non-renewing. There is an additional fixed selective death in the non-renewing fraction and renewal-exit population based on stereology data. Annual turnover is constant throughout life (2 total estimated parameters: annual turnover and renewal exit rate).

The stereological data used for models 9-11 were collected from 5 stereology studies. These studies[3–7] have quantified the total number of DG and CA neurons in healthy controls across ages. There is great variability of cell numbers at all ages, so to get a rough estimate of stereological numbers we divided the dataset in individuals under 50 and individuals over 50 and calculated the mean cell numbers and mean age. The mean age, DG and CA numbers for individuals with ages below 50 were 32.9, 18.0 and 19.9 respectively. The mean age, DG and CA numbers for individuals with ages above 50 were 68.4, 14.9 and 14.6 respectively. We therefore made a simplification and modelled a stable cell number of DG and CA neurons from ages 0-30 followed by a decline. Initial cell numbers were 18 and 20 million neurons for DG and CA neurons, respectively. These cell numbers then decline to 15 million neurons within both the DG and CA at 70 years old. These numbers serve as constraints to limit the number of free parameters in models 9-11.

For each candidate model, we simulated the age distribution over time, integrated it with the atmospheric $^{14}C$ curve, and compared the resulting modelled $^{14}C$ values with the measurements. Since our samples were collected both from the Department of Forensic Medicine in Stockholm (KI donatum) and Miami Brain Endowment Bank, two different atmospheric $^{14}C$ were used to account for local differences in atmospheric $^{14}C$. Simulations were performed on a global scale using Markov Chain Monte Carlo (MCMC) simulations to explore thousands of parameter combinations to identify which models and parameter ranges that best explained the data. We further refer to this as global modelling. After determining the best-supported model structure, we then applied an individual modelling approach in which the model structure was fixed and only one key parameter was fitted separately for each sample. This allowed us to estimate individual rates and compare these estimates across groups. For individual sample comparisons, we modelled individual annual turnover rates by fixing the other parameters, based on best fit values from the global MCMC models. The individual turnover rate is very sensitive to changes in renewing fraction and the chronological age, which also varies between individuals. The average cell age, however, is a cumulative measure that depends on the renewing fraction, individuals' chronological age and annual turnover, and is therefore a more stable interpretation of total cell renewal. We therefore modelled the average cell age and calculated a delta age (individual chronological age – average cell age) and compared this measurement between individuals. This limits the effect of specific parameter estimations on interindividual variability. Delta age is a positive number (units: years). Values close to zero indicate low cell renewal.

#### Modelling of hippocampal non-neurons

We measured the $^{14}C$ concentration from hippocampal non-neurons (glial cells, endothelial cells, blood cells, etc. that are negative for neuronal marker NeuN) (Sup Fig. 7a-d). Weights for each sample were calculated (Supplementary Table 9) for bomb curve delays of 0, 0.5, 1, 1.5 and 2 years, values that account for transit times from the atmosphere to the food chain. The weights with the smallest coefficient of variation were selected for further modeling: bomb curve delay 0. We next performed global Monte Carlo simulations for Scenarios 1-8 at bomb curve delays of 0, 0.5, 1, 1.5 and 2 years. A model was considered the best fit if it had the best AIC and had a significantly better fit (loglikelihood test) than the next best scenario with less complexity. The best fit was model 5 for a bomb curve delay of 0.5 years. This is consistent with previous modelling control + alcohol + cocaine groups (ref Alkass et al.)

For individual modeling, we fixed the renewing fraction to 90 to allow for most samples to get a modelled turnover rate value (Supplementary Fig. 7e). From the individual turnover rates, we modelled each sample average cell age and calculated the individual person’s chronological age-average cell age difference to get a delta age (Supplementary Fig. 7f). Two multiple linear regression models were constructed to examine the effects of age, diagnosis group (Control, Depression, Other) and their interaction on non-neuronal cell turnover rate and delta age rate. While the regression models significantly predicted both turnover rate ($F(5, 114) = 6.89$, $p < 0.0001$, $R^2 = 0.23$) and delta age rate ($F(5, 114) = 22.64$, $p < 0.0001$, $R^2 = 0.50$) in non-neuronal cells, with age as the only significant predictor in both models ($\beta = -0.001$, $p = 0.017$; $\beta = 0.239$, $p < 0.0001$, respectively), neither group nor the age $\times$ group interaction reached significance, though the modest sample size ($n = 120$) and deviation from normality in the turnover rate residuals (Shapiro-Wilk $W = 0.41$, $p < 0.0001$) should be considered when interpreting these findings (for full analysis see Supplementary Table 14).

No significant difference in the proportion of non-neuronal cells with low delta age values was observed between the Control and Depression groups across multiple thresholds (delta age $< 5$: $p = 0.19$; delta age $< 7$: $p = 0.06$; delta age $< 10$: $p = 0.33$, two-sided Fisher's exact test), although the trend at the delta age $< 7$ threshold and the relatively modest sample size of the Depression group ($n = 28$) suggest the analysis may have been underpowered to detect a potential subpopulation effect. For better comparison with previously published data, we use the same parameters for modelling missing non-neurons $^{14}C$ values for purity corrections of the NeuN+ samples: renewal fraction 0.64 and turnover rate of 3.23%[2]).

#### Mathematical modelling of hippocampal neurons

The $^{14}C$ concentration was measured from hippocampal neurons in a total of 113 individuals. One sample had no technical reason for exclusion but had such a low $^{14}C$ level that it is an impossible value. It was included in calculating weights but was otherwise excluded for downstream analysis. Samples were assigned clinical groups of controls (including healthy controls [n=28] + individuals with history of alcohol or cocaine use [n=41 total], total n=69), patients with depression (including individuals with one major depressive episode [MDE, n=12] and patient with recurrent depressive disorder [RDD, n=13], total n=25) and “others” (including individuals with mixed substance use, too little data for classifications or other psychiatric disorders, n=18) . There is a significant incorporation of postnatal $^{14}C$ in all groups (Fig. 4c-d and Supplementary Fig. 5a-e). We calculated weights for each sample and performed modelling on models 1-11 at bomb curve delays 0, 0.5, 1, 1,5 and 2 years (Supplementary Table 11). We had noticed in previous studies that, when modelling neuronal populations, there could be two possible solutions, a high turnover solution and a low turnover solution, and that the high turnover was favored due to producing estimates with less variability. This is a purely technical bias, and to favor low turnover solutions, we apply a prior[2]. Model 11 was best when modelling all samples together, healthy controls, controls including alcohol and cocaine abuse, and the two depression groups together (Supplementary table 11). This was also the best model in a previous study by Alkass et al.[2]

To investigate interindividual variability and investigate group differences, we modelled individual turnover using model 11, fixing the renewal exit rate to the best fit value of the pure control group (3.4% per year). We were able to get modelled values for a total of 104 samples (control: n=66, MDE: n=12, RDD: n=12, other: n=13, Supplementary table 12, Supplementary Fig. 8g). The median annual turnover rate, within the renewing fraction, of all samples was 2.33% (1.97-3.53 CI of median).

We wanted to compare the number of cells generated per day with this model against the best model in Spalding et al.[8], which estimated a generation of 700 new cells per day. Assuming an annual turnover of 2.33% (1.97-3.53 CI of median) and renewal-exit rate of 3.4% , we estimated that it would correspond to approximately 570-1100 new neurons generated per day in each hippocampus at age 20 (assuming 18 million DG neurons as calculated by stereology data), and about 400-910 per day at age 50 (assuming 16,8 million DG neurons per stereology and modelling), and around 370-890 at age 70 (assuming 15.7 million DG neurons per stereology and modelling) (see Supplementary Methods for stereology and calculation details, Supplementary table 13). As has been remarked in previous studies, and discussed above, individual turnover rates are highly variable and greatly depend on the renewing fraction and renewal exit rate, values that also might vary in each individual case. As with the non-neural fraction, we used delta age (individual’s chronological age – average cell age) as a measure of total lifetime cell renewal. We therefore calculated the delta age from individual turnover for comparison (Supplementary Fig. 8h).

We performed multiple linear regression analyses on both individual turnover rates and delta age and found that, with age, diagnostic group, and their interaction as predictors, the model was significant for turnover rate ($F(5, 97) = 2.60$, $p = 0.030$, $R^2 = 0.12$) but not delta age ($F(5, 97) = 2.14$, $p = 0.067$, $R^2 = 0.10$), with a significant age × other group interaction for delta age ($\beta = 0.231$, $p = 0.017$) indicating that the age–delta age relationship differed in the other group relative to controls (Supplementary Table 15). There was no significant difference in delta age between controls and depression subjects ($p = 0.9242$, Mann-Whitney T test, Fig. 4e). However, delta age values in the depression group appeared to be distributed in two groups, individuals with almost no neurogenesis with delta age between 0-1 years and individuals with higher delta age. A significantly higher proportion of individuals in the depression group subjects showed delta age values below 1 year compared to controls ($p = 0.0291$, two-sided Fisher's exact test, depression group: 20.83% [5/24], control group: 4.55% [3/66], Fig. 4f), suggesting a subpopulation of individuals with markedly lower delta age within the Depression group. Although the proportion of samples with a delta age below 1.5 and 2 years was approximately twice as high in the depression group as in controls (1.5 years: 20.8% [5/24] vs 9.1% [6/66]; 2 years: 25.0% [6/24] vs 12.1% [8/66]), these differences did not reach statistical significance (two-sided Fisher's exact test, $p = 0.1544$ and $p = 0.1871$, respectively), possibly reflecting the limited sample size. We could not find any significant correlation with years of depression and delta age (Supplementary Fig. 9a).

Lower delta age could be the result of shut off or reduced neurogenesis of shorter periods or throughout life. To explore whether a normal turnover rate could be possible during childhood we modelled theoretical delta age when assuming a control turnover rate from birth and then allowing either no or 10% (thus reduced by 90%) turnover after age 5, 10, 15, 20 and 25 years of age. Control turnover rate was selected by taking the median of the pure healthy control individual turnover rate (2.37%). We found that when allowing no turnover after the age of 15, most low delta age samples had a delta age above 1 and would not have been included in the low delta age group (Fig 4g). Similarly, when allowing for only 10% of healthy turnover after age of 5, 3 out of the 5 low delta age samples would not have been in the below 1 group. All samples would have had a delta age over 1 year when reducing the turnover to 10 or 0% after age 20 (Fig. 4h). This suggests that the subpopulation of depressed patients with low neurogenesis must have had this altered neurogenesis since early life.
